# Long-term nitrogen additions and mycorrhizal hyphae jointly shape free-living diazotroph communities and their nitrogen fixation potential

**DOI:** 10.64898/2026.12.04.770599

**Authors:** Brandon Kristy, Lana Wheatley, Holly Vander Stel, Sarah E. Evans

**Affiliations:** Department of Integrative Biology, Michigan State University, East Lansing, MI, USA; W.K. Kellogg Biological Station, Michigan State University, Hickory Corners, MI, USA; Department of Microbiology, Genetics, and Immunology, Michigan State University, East Lansing MI, USA

**Keywords:** Arbuscular mycorrhizal fungi, free-living nitrogen fixation, nitrogen fertilization, hyphosphere, bacterial-fungal interactions, bioenergy cropping systems

## Abstract

Arbuscular mycorrhizal fungal (AMF) hyphae create a distinct soil microhabitat, the hyphosphere, by altering carbon, water, and nutrient availability. These same conditions regulate nitrogenase in free-living diazotrophs, but while AMF and diazotroph communities frequently covary in soil, their correlations cannot show whether hyphae actively shape diazotroph communities and their free-living nitrogen fixation (FLNF) potential, or how long-term N fertilization alters the hyphosphere’s influence on diazotroph community assembly. To address these questions, we installed paired in-growth cores that allowed or suppressed hyphae along a 16-year switchgrass (*Panicum virgatum*) N-fertilization gradient (0–196 kg N ha⁻¹ yr). Within in-growth cores, we characterized diazotroph (*nifH*) and AMF communities (*LSU*), extraradical hyphae (ERH) length, and FLNF potential. We found that long-term N gradually reduced diazotroph diversity by 30%, but AMF diversity and composition mainly shifted at high N. Hyphal access successfully doubled ERH length, produced drier soil with more organic matter, and depleted anaerobic Fe(III)-reducing diazotrophs, the same lineages also lost under high N. Hyphae-enriched cores contained a larger proportion of AMF–diazotroph associations, driven by negative co-occurrence with anaerobic diazotrophs. Long-term N, by contrast, pruned AMF-diazotroph networks through species loss, mainly of AMF taxa. FLNF potential was 3.3-fold lower in all fertilized plots (> 0 kg N ha^-1^) and was 49% higher in hyphae-suppressed cores, regardless of diazotroph diversity or community composition. Together, these results show that AMF hyphae structure diazotroph communities and FLNF by modifying the physical soil habitat, while long-term N suppresses FLNF regardless of shifts in diazotroph community composition.

## 1.0 Introduction

Arbuscular mycorrhizal fungi (AMF) are obligate mutualists with ∼70% of land plants (Brundrett & Tedersoo, 2018), using extraradical hyphae (ERH) to forage soil nutrients for plant-derived carbon (C) (Govindarajulu et al., 2005; Jakobsen et al., 1992; Kiers et al., 2011). As ERH extend beyond roots, they form the hyphosphere, a soil microhabitat with distinct bacterial communities (Emmett et al., 2021; Kakouridis et al., 2024; Scheublin et al., 2010; Wang et al., 2022; Zhang et al., 2022). ERH shape this community by releasing plant-derived C (Johnson et al., 2002; Kakouridis et al., 2024), which supports energetically costly nutrient mining processes such as organic-N mineralization (Atul-Nayyar et al., 2009; Nuccio et al., 2013; Rozmoš et al., 2022) and P-solubilization (Duan et al., 2023; Jiang et al., 2021; Wang et al., 2016). ERH also modify the physical microhabitat, transporting soil water to their hosts (Kakouridis et al., 2022) and altering soil aggregation and water repellency (Rillig & Mummey, 2006; Rillig et al., 2010). However, research on hyphosphere activity has focused largely on nutrient mining, leaving other C-dependent bacterial processes, particularly free-living N fixation (FLNF), largely unexplored. FLNF by non-symbiotic diazotrophs is among the most energetically costly bacterial processes (16 ATP per N_2_ reduced; Seefeldt et al., 2009), and the enzyme responsible for fixation, nitrogenase, is tightly regulated by labile-C, oxygen (O_2_), and N (Dittmann et al., 2025; Dixon & Kahn, 2004; Smercina et al., 2019b), which are the same conditions ERH modify through C-exudation (Kakouridis et al., 2024; Toljander et al., 2007), water uptake (Kakouridis et al., 2022), and N-acquisition (Govindarajulu et al., 2005). Yet how ERH shape diazotroph communities and their FLNF potential is poorly resolved. Putative diazotrophs have been isolated from AMF hyphae (Shi et al., 2021), and diazotroph and AMF communities frequently covary in soil sequencing data and co-occurrence networks (Yu et al., 2021; Xiao et al., 2023; Zhou et al., 2023). However, these correlations cannot distinguish whether ERH actively shape diazotroph communities or whether both guilds respond similarly to the same soil conditions, a distinction that necessitates manipulating hyphal access. Moreover, even if AMF ERH alter diazotroph community composition, composition often fails to accurately predict FLNF (Smercina et al., 2020, 2021; Vázquez et al., 2026) because nitrogenase activity is tightly linked with current resource conditions, including soil N availability.

Soil N-fertilization history is therefore likely to constrain FLNF through two broad pathways operating at different timescales. Within a growing season, currently available inorganic N represses nitrogenase transcription (Dixon & Kahn, 2004). As a result, diazotrophs redirect energy toward N assimilation or organic-N mineralization (Klassen et al., 2001; Norman & Friesen, 2017). These physiological shifts can occur rapidly (Zhang et al., 1993) and need not involve large changes in community composition. Under field conditions, FLNF often tracks current abiotic conditions more closely than diazotroph diversity (Kristy et al., 2025), and microbial process rates for some bacterial functions can respond faster than community composition (Allison & Martiny, 2008; Berga et al., 2012). However, repeated N additions over many seasons may filter diazotroph communities by altering soil chemistry, particularly pH, selecting for compositionally distinct assemblages (Fan et al., 2019; Frey et al., 2023; Hu et al., 2021; Zhou et al., 2021) with lower FLNF (Fan et al., 2019; Roley et al., 2018; Tang et al., 2017). Notably, long-term N may also alter the hyphosphere microhabitat by altering plant-AMF nutrient exchange. As N availability increases, plants invest less in AMF (Jach-Smith & Jackson, 2020; Treseder, 2004), hyphosphere nutrient mining decreases or shifts towards P-acquisition (Li et al., 2026; Peng et al., 2026), and AMF communities shift toward less cooperative or stress-tolerant taxa (Egerton-Warburton et al., 2007; Williams et al., 2017). Together, these changes could weaken the hyphosphere as a selective habitat for diazotrophs under high-N, yet how long-term N affects diazotrophs in the AMF hyphosphere is also unknown.

Testing these effects requires a system in which (a) N has acted over many seasons and (b) hyphal access is manipulated, which short-term mesocosm studies cannot provide. Here, we used a 16-year switchgrass (*Panicum virgatum*) N-fertilization gradient at the Kellogg Biological Station, where long-term N has reduced FLNF (Roley et al., 2018), restructured soil bacterial networks (Li et al., 2021), and replaced AMF-derived N in plant uptake (Jach-Smith & Jackson, 2020). Further, plots receiving 84 kg N ha⁻¹ yr⁻¹ or more were also limed to counter acidification, so the gradient spans both acidified, unlimed plots and neutralized, limed plots. To investigate how AMF ERH may directly influence diazotroph community composition and FLNF potential, we installed paired in-growth cores that either allowed hyphal access (30 µm mesh) or suppressed it (0.45 µm mesh) across six N rates (0–196 kg N ha⁻¹ yr⁻¹). After 90–115 days belowground, we characterized AMF and diazotroph communities, ERH length and FLNF potential. We measured FLNF in ¹⁵N₂ incubations supplied with labile C under standardized soil moisture and O_2_, which allows us to test whether shifts in community composition caused by hyphae or long-term N altered FLNF independent of the immediate resource effects in the field.

Using this experimental system, we addressed four questions. (1) How does long-term N restructure AMF and diazotroph communities? We hypothesized that N would reduce diversity and shift composition in both guilds, with stronger effects on AMF because they depend on plant C investment, which may decline as N increases (Jach-Smith & Jackson, 2020; Treseder, 2004). (2) Do AMF hyphae impose an additional filter on diazotroph community composition, and does that depend on N? We hypothesized that hyphae would alter diazotroph composition by changing C supply and soil moisture in the hyphosphere, and that this effect would weaken with increasing N. (3) How do hyphal access and long-term N influence AMF–diazotroph associations? We expected hyphal access to increase AMF–diazotroph associations by bringing diazotrophs into closer contact with hyphae and their C supply. These associations could be positive, if diazotrophs benefit from hyphal C, or negative, if both guilds compete for inorganic N or other resources (Faghihinia et al., 2024; Sun et al., 2023). We further expected fewer associations at high N and tested whether this reflected the loss of potential partners from the species pool or weaker associations among the taxa that persist. Because N reduces C allocation to AMF, we expected the effect of hyphal access on associations to be strongest under low N. (4) Do changes in diazotroph community composition, whether caused by long-term N, hyphal access, or their interaction, explain FLNF potential? If community composition controls N-fixation potential, FLNF should covary with diazotroph diversity and composition across the N gradient, and differences between core types should be explained by the abundance of hyphae-responsive or AMF-associated diazotrophs. If instead FLNF responds to these treatments independent of community composition, then N and hyphal access may influence N-fixation by changing properties of the diazotroph community that composition does not capture, such as diazotroph abundance or physiological regulation of nitrogenase activity.

## 2.0 Methods

### 2.1 Site Description and Experimental Design

The experiment was conducted at the Kellogg Biological Station’s Great Lakes Bioenergy Research Center (GLBRC) field site in southwestern Michigan, USA (42°23’N, 85°22’W). The soils are classified as Alfisol loams (Kalamazoo series Typic Hapludalfs) formed from glacial outwash (Crum and Collins, 1995). Switchgrass (*Panicum virgatum* L. var. Cave-in-Rock) is our plant host, a candidate bioenergy crop whose perenniality and deep roots can improve bioenergy sustainability by sequestering carbon belowground (Anderson-Teixeira et al., 2009; Schwartz and Amasino, 2013). In switchgrass, FLNF may contribute up to ∼35 kg N ha yr^-1^ when N-additions are low (<56 kg N ha^-1^), suggesting that FLNF, if properly harnessed, could offset N-fertilizer demands for bioenergy crops, further improving bioenergy sustainability (Roley et al., 2018).

In this N gradient experiment, switchgrass was seeded in the summer of 2008, and N treatments were established in 2009 and include four randomized blocks, each containing eight N fertilizer treatments that range from 0 to 196 kg N ha^-1^ yr^-1^. Fertilizer is applied annually in the late-spring by spraying liquid fertilizer as urea-ammonium-nitrate (UAN: 28% N solution), and herbicide is occasionally applied to kill cool season grasses prior to switchgrass emergence. Switchgrass is harvested once annually after the first killing frost (late October). In May 2018, pelletized limestone was surface-applied to the higher-N treatments to offset fertilizer-induced soil acidification, at rates that increased with N treatment: 2.2 Mg ha⁻¹ at 84 kg N ha⁻¹ yr⁻¹; 5.6 Mg ha⁻¹ at 112 and 140 kg N ha⁻¹ yr⁻¹; 6.7 Mg ha⁻¹ at 168 kg N ha⁻¹ yr⁻¹; and 7.8 Mg ha⁻¹ at 196 kg N ha⁻¹ yr⁻¹. Treatments receiving ≤56 kg N ha⁻¹ yr⁻¹ were not limed. Here, we installed in-growth cores across six of eight N treatments: 0, 28, 56, 84 (limed), 140 (limed), and 196 kg N ha^-1^ yr^-1^ (limed). Switchgrass aboveground dry matter yield for 2024 was obtained from the KBS GLBRC data catalog (dataset 234; harvested 30 October 2024). Because yield is measured once per plot, it was analyzed at the plot level with a linear model including N treatment and block (n = 24 plots across the six sampled N rates), followed by Tukey comparisons. To estimate where yield stopped responding to N, we fit a linear-plateau model with block-specific intercepts across all eight N rates in the experiment.

To manipulate extraradical hyphae (ERH) in the field, we installed paired in-growth cores, in triplicate, across six N treatments: One ‘hyphae-enriched’ core and one ‘hyphae-suppressed’ core. Similar to Wang et al. (2022), each in-growth core is a PVC cylinder (Diameter = 6 cm; Volume = 141.3 cm^3^) capped on both sides, and each cap of the in-growth core has holes drilled into each side (Surface Area = 25 cm^2^). The hyphae-suppressed core is double layered with 0.45 μm mesh, preventing the proliferation of ERH and plant roots. The hyphae-enriched core is double layered with 30 μm mesh, allowing the proliferation of ERH, but not plant roots. We collected soils from each N treatment eight days after the fertilizer application by taking ∼30 soil cores (1.25 cm diameter) at a 20 cm depth (May 28, 2024). Soils were taken back to the lab, sieved to 2 mm, packed into each of the in-growth cores (90 – 100 g), and stored at 4°C until installation. We installed the in-growth cores five days after soil collection and 13 days after N-fertilization. For each N treatment plot, we installed triplicate pairs of both hyphae-enriched and hyphae-suppressed cores at ∼15 cm depth directly against a switchgrass root system. In total, 144 in-growth cores were installed (6 N treatments × 4 blocks × 2 in-growth core types × 3 paired replicates). The in-growth cores remained belowground for 90 – 115 days. The first two treatment blocks (1,2) were harvested after 90 days of incubation, and the last two treatment blocks (3,4) were harvested after 115 days. At each harvest, soils adjacent to each in-growth core was collected as a reference sample for current field conditions and analyzed for the same physicochemical properties.

### 2.2 Soil Sampling and Physicochemical Properties

After harvest, in-growth cores were deconstructed in the lab and subdivided into four subsamples: A fresh (4°C) subsample for the FLNF potential, a flash-frozen (-80°C) subsample for microbiome profiling, an air-dry subsample for ERH length, and an oven-dry (95°C) subsample for gravimetric soil moisture and soil physicochemical properties. We determined gravimetric soil moisture by oven drying 20 g fresh soil at 95°C for at least 48 hours and re-weighing the mass after drying. We subsequently ground the oven-dry soil samples and submitted them to a soil testing lab (Spectrum Analytic, Fayette, Ohio) to obtain standard measurements for soil pH, soil organic matter (SOM), macro-nutrients (P, K, Mg, Ca, S), and micro-nutrients (B, Cu, Fe, Mn, Zn).

### 2.3 Diazotroph Community Analysis

We determined the diversity and composition of the free-living diazotroph community by sequencing the *nifH* gene. After extracting DNA from 0.25 g of soil (Qiagen MagAttract Powersoil Pro Kit, QIAGEN, Germantown, MD, USA), we used the degenerate primers IGK3 and DVV in a two-stage PCR reaction (Smercina et al., 2021). The first stage amplifies the *nifH* amplicon; the second stage attaches an Illumina linker sequence to the *nifH* amplicon. Reaction components and protocol can be found in **Table S1**. Stage two PCR products were cleaned with SeraMag beads (1.2x volume ratio) and diluted to 1-10 ng μl^−1^ before they were submitted to the Michigan State University RTSF Genomics Core Facility for library preparation and sequencing on the Miseq platform (Illumina) with a standard reagent kit v.2 and 2 x 250 bp paired-end reads.

Within 48 hours of harvest, we measured FLNF potential rates of the diazotroph community by incubating fresh soil subsamples with ^15^N_2._ As outlined in Smercina et al. (2019a), we added a C-cocktail in water (pH 7.45) to each fresh soil sample to 65% water holding capacity, which removes C-limitation from the community and is comprised of an equal mixture of carbohydrates and organic acids (Smercina et al., 2021). After applying the C-cocktail, vials were sealed and evacuated; the ambient atmosphere was replaced with 1 mL of sulfuric acid-washed ^15^N_2_ gas (Sigma-Aldrich, Inc., St. Louis, MO, USA), 10% O_2_, and 90% UHP-He. We also included a set of reference soil samples that received 1 mL unlabeled UHP-^14^N_2_ gas. We incubated the soils for 72 hours before flash freezing in liquid-N_2_. The soils were subsequently dried at 95°C for 48 hours, ground to a fine powder using a mortar and pestle and weighed into tin capsules for ^15^N isotope analysis following standard procedures at Michigan State University’s Stable Isotope Facility (East Lansing, Michigan). FLNF potential rates were calculated using the following formula:

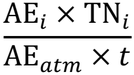

AE_i_ represents ^15^N atom% excess compared to the unlabeled reference sample, TN_i_ represents the total nitrogen (TN) content in the sample (TN% × sample mass), AE_atm_ represents the ^15^N atom% excess in the vial’s atmosphere (assumed to be 98 atom%), and t is the incubation time in days (Roley et al., 2018; Smercina et al., 2020). We divided this by the dry mass of the sample to express fixation as μg N fixed g^-1^ dry soil day^-1^.

### 2.4 AMF Community Analysis

We characterized the AMF community by sequencing a portion of the *28S* large subunit (*LSU*) rRNA gene using the *LROR* and *FLR2* primers (Bunyard et al., 1994; Trouvelot et al., 1999) with Illumina-adapted linker sequences (**Table S1).** The PCR products were cleaned with SeraMag beads (0.9x volume ratio) and diluted to 1-10 ng μl^−1^ before they were submitted to the Michigan State University RTSF Genomics Core Facility for library preparation and sequencing on the AVITI platform with a Cloudbreak Freestyle 600 cycle reagent kit.

To quantify ERH establishment across the in-growth cores, we extracted ERH from 20 g air-dry soil subsamples taken from each in-growth core. Soil subsamples were suspended in deionized water and washed through a 500 μm and 212 μm sieve stack. The residue from the 212 μm sieve was rinsed into a 15 mL tube and stained with 0.05% trypan blue for at least 24 hours. The stained residue was rinsed through a 30 μm sieve and vacuum filtered onto a 0.45 μm filter. Two filters were used per sample to quantify ERH length using a modified gridline intercept method at 100× magnification (Boddington et al., 1999), comprising a total of 50 fields of view per sample (25 fields of view per filter).

### 2.5 Sequence Processing and Bioinformatics

For the *nifH* library, we processed sequences using a modified version of the NifMAP pipeline (Angel et al., 2018), as in Kristy et al. (2025). Forward and reverse reads were merged and quality filtered with USEARCH v.11.0.667. Non-nifH homologous sequences were removed with hmmsearch v.3.4 (https://hmmer.org). The remaining sequences were dereplicated and clustered into operational taxonomic units (OTUs) at 97% sequence similarity with USEARCH. Representative OTU sequences were frameshift-corrected and translated into amino acid sequences with FrameBot (Wang et al., 2013). Sequences encoding homologous proteins were then removed using three additional HMMs in hmmscan v.3.4 (Angel et al., 2018). These proteins were the chlorophyllide reductase iron protein subunit X (BchX) and the light-independent protochlorophyllide reductase iron-sulfur ATP-binding proteins (ChlL and BchL). The remaining nifH OTUs were classified with a naïve Bayesian classifier in scikit-learn (Bokulich et al., 2018) against the NFixDB nifH database (Bellanger et al., 2024).

For the LSU rRNA library, we processed sequences using the pipeline and reference database of Delavaux et al. (2024). Briefly, reads were quality- and length-filtered and resolved into amplicon sequence variants (ASVs) with DADA2. Forward and reverse reads were aligned to the AMF reference database, and the concatenated alignments were placed phylogenetically onto a reference backbone tree. Only ASVs placed within the *Glomeromycota* were retained.

For diversity analyses, *nifH* and *LSU* counts were rarefied to 3,000 and 500 reads per sample, respectively. These depths were chosen from rarefaction curves to balance curve saturation against sample retention (**Figure S1**). Rarefaction was repeated over 100 iterations with BRCore v2.0.4 (Aponte Rolón et al., 2026), and samples below these depths were removed (8 *nifH* and 27 *LSU* samples). Two *LSU* samples shared no ASVs with any other sample and were excluded from all community-level analyses; retaining them did not change the results. Alpha diversity was estimated as Hill numbers of order q = 1 (exponential of Shannon entropy) with hillR v.0.5.1 (Chao et al., 2014). Community dissimilarity was calculated as Bray–Curtis dissimilarity on relative abundances in phyloseq v.1.54.2 (McMurdie & Holmes, 2013).

### 2.6 Statistical Analyses

Our experiment followed a split-plot design where N treatments were applied to whole plots within four randomized blocks, and one hyphae-suppressed and one hyphae-enriched core were installed as a pair at three locations per plot. All univariate responses were analyzed with linear mixed models in lme4 v.2.1-0 and lmerTest v.3.2-1 (Bates et al., 2015; Kuznetsova et al., 2017). These responses were diazotroph and AMF hill numbers, FLNF, ERH length and soil chemical properties. Fixed effects were N treatment, core type, their interaction, and treatment block. We included treatment block as a fixed effect to control for variation due to different harvest dates between blocks 1-2 and 3-4. Plot and core pair nested within plot were included as random intercepts. Soil moisture was included as a covariate in the FLNF and ERH models. AMF Hill numbers, FLNF, ERH and right-skewed soil variables were log-transformed. Significance was assessed with Type II F tests using Kenward–Roger degrees of freedom (Kenward & Roger, 1997) with pbkrtest v.0.5.5 (Halekoh & Højsgaard, 2014). For soil chemistry, p-values were adjusted with the Benjamini–Hochberg (BH) procedure across variables (Benjamini & Hochberg, 1995). Model fit was evaluated with simulated residuals in DHARMa v.0.4.7 (Hartig, 2024). Fit was also compared against equivalent generalized linear mixed models in glmmTMB v.1.1.14 (Gaussian for Hill numbers; Gamma with a log link for FLNF and ERH; Brooks et al., 2017).

Estimated marginal means and Tukey-adjusted comparisons among N treatments were calculated with emmeans v.2.0.4 (Lenth & Piaskowski, 2026). Planned contrasts compared the unfertilized control with all fertilized plots, and separately with the unlimed (28–56 kg N ha⁻¹) and limed (84–196 kg N ha⁻¹) fertilized plots. Contrasts were tested both across and within core types. To express change in alpha diversity along the gradient, we refit the Hill number models with N rate as a continuous predictor. We then estimated the percent change between 0 and 196 kg N ha⁻¹.

Effects of N treatment, core type and their interaction on AMF and diazotroph community composition were tested with PERMANOVA in vegan v.2.7-6 (Anderson, 2001; Oksanen et al., 2026) using 9,999 permutations. To respect the split-plot design, each effect was tested at the level at which it was applied. Core type and the N × core type interaction were tested by permuting core types within pairs. N treatment was tested against variation among plots by permuting N treatments among plots within blocks. Where the interaction was significant, core type effects were tested within each N treatment, with Holm adjustment. Communities were visualized with two-dimensional non-metric multidimensional scaling (NMDS; stress: diazotrophs = 0.13, AMF = 0.14). Soil properties, soil moisture, FLNF and ERH were fitted to the ordinations with envfit using plot means (n = 24) and 9,999 permutations within blocks. To assess whether diazotroph and AMF composition covaried, AMF NMDS scores were also fitted as vectors onto the diazotroph ordination, using samples present in both datasets.

To identify differentially abundant taxa responding to N treatment, core type, or their interaction, we use DESeq2 v.1.50.2 (Love et al., 2014) on unrarefied counts. Because DESeq2 does not accommodate random effects, counts from replicate cores were summed within each plot and core type. Taxa present in fewer than 10% of these units were removed, size factors were estimated with the “poscounts” method, and fold changes were shrunk with apeglm v.1.32.0 (Zhu et al., 2019). N treatment was scaled to 20 kg N ha⁻¹ increments, and taxa with BH-adjusted p < 0.05 were considered significant. Core type differences were tested within plots using only complete core pairs (∼ plot + core type), and results were confirmed on individual cores within pairs. N responses were estimated separately within each core type (∼ block + core type + core type:N). Differences in N response between core types were tested within plots (∼ plot + core type + N × hyphae-enriched).

To identify diazotrophs whose response to N depended on AMF hyphae, we focused on OTUs that declined with N in both core types. Among these, OTUs whose N response differed significantly between core types (BH-adjusted p < 0.10 within this subset) were classified by whether their decline was steeper in hyphae-enriched or hyphae-suppressed cores. The summed relative abundance of each group was calculated in every core. Both abundances were then added as predictors to the FLNF mixed model described above, testing whether they explained FLNF beyond the treatment effects.

We constructed AMF–diazotroph co-occurrence networks with SpiecEasi v.1.99.0 (Kurtz et al., 2015), using samples present in both datasets that met both rarefaction depths. Diazotrophs were analyzed at the genus level and AMF at the ASV level. A single set of taxa, filtered by prevalence and mean relative abundance within each domain, was used for all networks, and each network included those taxa detected in at least three of its samples. Counts were centered log-ratio transformed within each domain, and plot means were removed to account for the split-plot design. Networks were inferred with Meinshausen–Bühlmann neighborhood selection (Meinshausen & Bühlmann, 2006). The sparsity parameter was selected with StARS using 100 subsamples (Müller et al., 2016). We considered edges selected in at least 50% of the network’s subsamples as stable. To improve sample counts within networks, we grouped N treatment networks at low (0–28 kg N ha⁻¹), intermediate (56–84 kg N ha⁻¹) and high (140–196 kg N ha⁻¹) N. Networks were built for each core type, for each N group within each core type, and for each N group with core types pooled. For each network, we calculated the number of taxa present and the number and proportion of positive and negative AMF–diazotroph associations. We also calculated AMF–diazotroph connectance, defined as the number of AMF–diazotroph edges divided by all possible AMF–diazotroph pairs among the taxa present. To test whether these properties differed between core types or N groups, we compared each observed difference with differences from 999 networks rebuilt after randomly reassigning the treatment labels. Core types were swapped between the two cores of each pair, and N treatments were shuffled among plots within each block, so that the randomization matched the experimental design. Because N groups contained different numbers of samples, differences in the number of taxa present were also confirmed after subsampling each N group to the same number of cores. We also tested whether diazotrophs positively associated with AMF were linked to FLNF. For each N group × core type network, we identified diazotroph genera with at least one stable, positive association with AMF. We then summed their relative abundance in each core. Each set was added as a predictor to the FLNF mixed model, with BH adjustment across sets, and was also tested within the samples of its own network.

### 2.7 Data Availability

The sequencing data presented in this study are available on the NCBI Sequence Read Archive PRJNA1562942. All relevant metadata, data tables, R code, and sequence processing shell scripts can be found at (https://github.com/B-Kristy/N-Grad-Manuscript).

## 3.0 Results

### 3.1 Switchgrass yields, soil chemical properties, and hyphal manipulation

In the sampling year, switchgrass yield increased from 3.6 Mg ha⁻¹ in unfertilized plots to 5.9–6.7 Mg ha⁻¹ at ≥ 56 kg N ha⁻¹ (F₅,₁₅ = 39.8, *P* < 0.001), with no differences among rates from 56 to 196 kg N ha⁻¹ (**Figure S2**). A linear-plateau model placed the yield plateau at ∼72 kg N ha⁻¹ (95% CI ≈ 60–83; ∼6.4 Mg ha⁻¹), indicating that N additions above 84 kg N ha⁻¹ exceeded crop demand. Long-term N additions altered most soil chemical properties (**Table S2**; **Figure S3**). Belowground, several chemical responses to N were non-linear and tracked soil liming amendments that occurred on N treatments ≥ 84 kg N ha^-1^. Relative to unfertilized plots, fertilized plots had lower K regardless of liming (unlimed: −26 ± 5%; limed: −18± 5%; *P*_adj_ ≤ 0.013; **Table S3**). Unlimed fertilized plots were acidified relative to the unfertilized plots (pH −0.28 ± 0.07 units; *P*_adj_ = 0.005) and had lower Ca (−19 ± 4%; *P*_adj_ = 0.005). In contrast, limed fertilized plots had higher pH than the unfertilized plots (+0.18 ± 0.06 units; *P*_adj_ = 0.022), along with higher Mg (+117 ± 13%), CEC (+36 ± 10%), S (+22 ± 6%) and total N (+15 ± 5%), and lower Mn (−24 ± 6%) and Zn (−32 ± 7%) (all *P*_adj_ ≤ 0.007). Soil moisture, buffer pH, SOM, P, B and Fe did not differ between the unfertilized control and either group of fertilized plots (*P*_adj_ ≥ 0.06).

ERH length was consistently higher in hyphae-enriched cores than hyphae-suppressed cores, on average twice as long (core type: *F_1,69.5_*= 82.3, *P <* 0.001; model estimates 468.8 vs. 1023.6 mm g^-1^ soil), confirming that mesh treatment effectively altered hyphal access between both core types (**Figure 1D**). Notably, hyphae-suppressed cores still contained a measurable amount of ERH (∼300 – 600 mm g^-1^ soil), so ERH length also includes hyphae already present in the field soil used to fill the in-growth cores rather than new hyphal growth alone.

**Figure 1:**
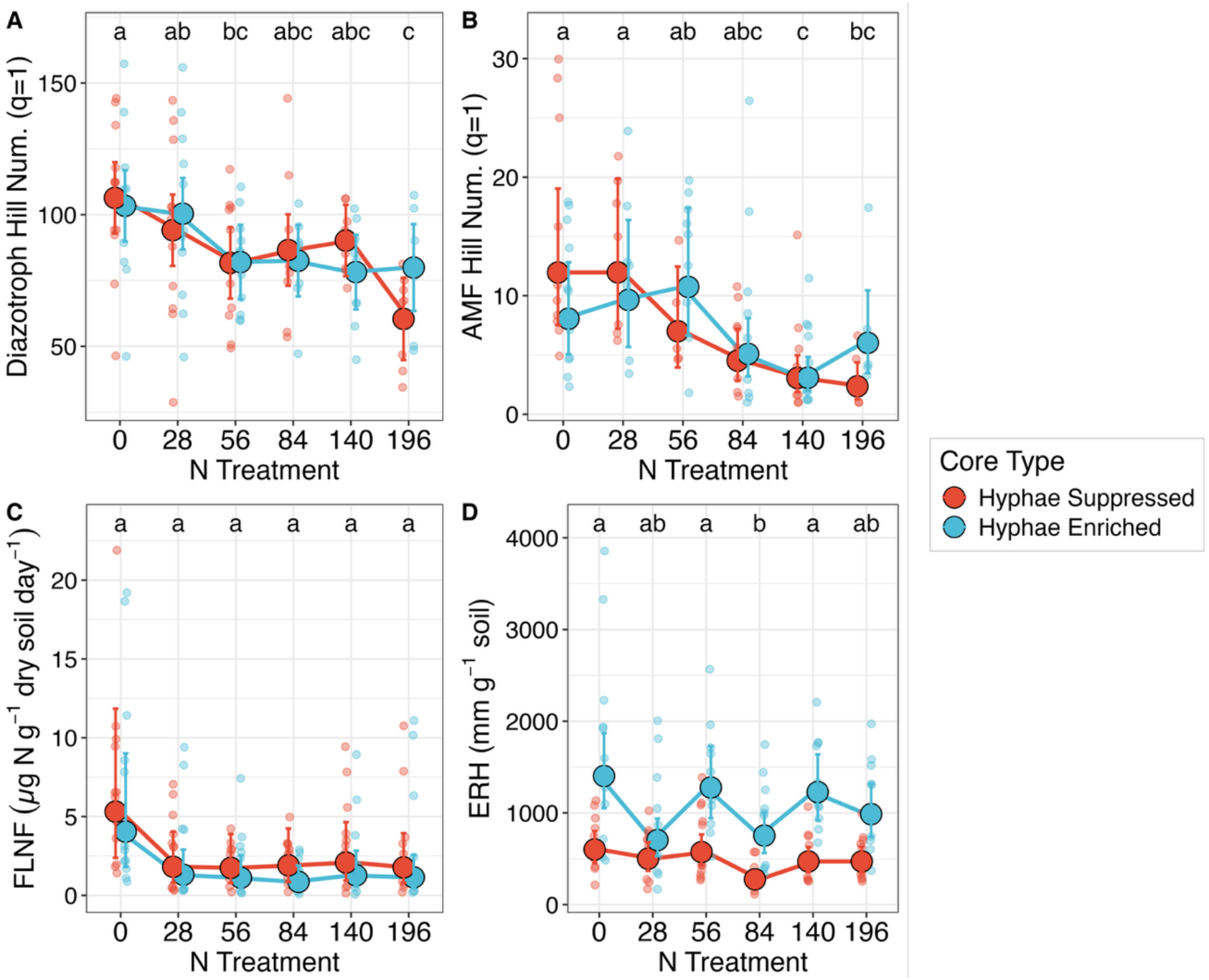
Effects of N fertilization rate and core type on (A) diazotroph diversity, (B) AMF diversity, (C) free-living N fixation (FLNF), and (D) extraradical hyphal (ERH) length. Diversity is expressed as Hill numbers of order q = 1 (exponential of Shannon entropy). Small points are individual cores; large points and error bars are model-estimated means with 95% confidence intervals for hyphae-suppressed and hyphae-enriched cores. Letters above each panel indicate differences among N treatments, averaged over core types (Tukey-adjusted, α = 0.05).

Core type significantly influenced soil moisture, SOM, Fe, Mn, and Zn. But no soil property had an N treatment x core type interaction (**Table S2;** *P*_ajd_ < 0.05). Hyphae-suppressed cores were 17 ± 6% wetter and had higher Fe and Mn than hyphae-enriched cores, whereas hyphae-enriched cores had 7 ± 1% higher SOM (**Figure S3**). Both core types, however, were wetter than the adjacent field soil at time of harvest (hyphae-suppressed: 69 ± 18%; hyphae-enriched: 44 ± 16%) and had higher Mn and Zn, but Fe in hyphae-enriched cores did not differ from field soil (6 ± 5%). Thus, our hyphae-enriched cores were closer to field conditions than hyphae-suppressed cores in soil moisture, Fe, and Mn.

### 3.2 Effects of long-term N and hyphae on both AMF and diazotroph communities

Both diazotroph and AMF alpha diversity (Hill numbers, *q* = 1) declined with long-term N, with no effect of core type or N treatment × core type on either community. From 0 to 196 kg N ha⁻¹, diazotroph alpha diversity declined by 30 ± 6% (*F*_1,22.4_= 21.9, *P* < 0.001). Diazotroph diversity was 26 ± 7% higher in unfertilized than in fertilized plots (*F*_1,13.7_= 16.4, *P* = 0.001) and was higher in unfertilized plots than in both unlimed (18 ± 7%; *F*_1,13.4_ = 6.86, *P* = 0.021) and limed fertilized plots (32 ± 8%; *F*_∼1,14.2_ = 20.3, *P* < 0.001). Specifically, diazotroph diversity was highest at 0 kg N ha⁻¹ (104.8 ± 4.8) and significantly lower at 56 kg N ha⁻¹ (81.8 ± 4.9) and 196 kg N ha⁻¹ (70.1 ± 5.7; *F*_5,15_ = 5.8, *P* = 0.004; **Figure 1A**). In contrast, AMF diversity in unfertilized plots did not differ from unlimed fertilized plots (2 ± 23%; ratio = 1.02 ± 0.23; *F*_1,12.9_= 0.01, *P* = 0.94) but was 157 ± 54% higher than in limed fertilized plots (*F*_1,12.3_ = 20.3, *P* < 0.001). AMF alpha diversity was highest at 0 kg N ha⁻¹ (9.8 ± 1.7) and 28 kg N ha⁻¹ (10.7 ± 2.1) and significantly lower at 140 kg N ha⁻¹ (3.1 ± 0.6) and 196 kg N ha⁻¹ (3.8 ± 0.8; *F*_∼5,14.2_= 8.0, *P* < 0.001; **Figure 1B**).

Long-term N influenced both FLNF potential and ERH length, but the N response was most pronounced between unfertilized (0 kg N ha^-1^) and fertilized (28 – 196 kg N ha^-1^) plots. FLNF was highest at 0 kg N ha^-1^ (4.6 ± 1.6 µg N g^-1^ soil day^-1^), which was 3.3 ± 1.2 times higher than all five fertilized treatments (*F_1,14.9_* = 10.02, *P =* 0.006). This comparison was similar for both unlimed fertilized (3.3 ± 1.2; F_1,15_= 8.94, *P =* 0.009) and limed fertilized (3.3 ± 1.3; F_1,14.8_=9.96, *P = 0.007*) plots. While this contrast was significant, FLNF variance among individual N treatments was high, resulting in no significant pairwise comparisons among individual N treatments (**Figure 1C**). Interestingly, after accounting for soil moisture, FLNF in hyphae-suppressed cores was 49 ± 25% higher than in hyphae enriched cores (F_1,69.4_ = 5.3, *P =* 0.02), but there was no significant N treatment × core type interaction. Like FLNF, ERH length was highest at 0 kg N ha^-1^ (919 ± 93 mm g^-1^ soil) – 1.4 ± 0.2 times higher than all five fertilized treatments (*F*_1,14.5_ = 9.3, *P =* 0.008). However, ERH did not decline linearly with increasing N additions (**Figure 1D**). The difference was clear for limed fertilized plots (49 ± 17%; F_1,14.3_=11.6, *P =* 0.004), but less so for unlimed fertilized plots (29 ± 16%; F_1,15_=4.0, *P =* 0.06). ERH was lowest at 84 kg N ha^-1^ for both core types (456 ± 46 mm g^-1^ soil) but was significantly higher at 0 kg N ha^-1^, 56 kg N ha^-1^ (856 ± 88 mm g^-1^ soil), and 140 kg N ha^-1^ (761 ± 71 mm g^-1^ soil; *F_∼5,14.9_* = 6.4, *P* = 0.002), with no significant N treatment × core type interaction.

N treatment was the main factor that structured both AMF and diazotroph communities (split-plot PERMANOVA; diazotrophs: *R^2^* = 17.5%, *P =* 0.0001; AMF: *R^2^* = 11.8%, *P =* 0.0018). Diazotroph communities from 0-28 kg N ha^-1^ and 140-196 kg N ha^-1^ separate along the NMDS axes (stress = 0.13; **Figure 2A**). Fitted at the plot level, Fe (*r^2^* = 0.7), Mn (*r^2^* = 0.55), S (*r^2^* = 0.47), Zn (*r^2^* = 0.45), soil moisture (*r^2^* = 0.46), pH (*r^2^* = 0.40), and total N (*r^2^* = 0.36) were significantly correlated with the diazotroph ordination (all *P* < 0.05; **Table S4**). High-N diazotroph communities were associated with high pH, S, and total N, properties that differed primarily in limed fertilized plots (**Table S3**). Low-N diazotroph communities were associated with high Mn and Zn. Core type had a smaller effect on diazotroph communities (*R^2^* = 2%; *P =* 0.0001) and interacted with N treatment (*R^2^* = 3.4%, *P* = 0.02). Differences between core types were most pronounced at 56 kg N ha^-1^ and 84 kg N ha^-1^ (N×Core Type comparisons; 56 kg N ha^-1^: R^2^ = 10.3%, *P_adj_ =* 0.02; 84 kg N ha^-1^: *R^2^* = 9.5%, *P_adj_* = 0.02), where the hyphae-suppressed cores were associated with higher soil moisture and Fe. Likewise, AMF communities from 0 – 56 kg N ha^-1^ separate from 84 – 196 kg N ha^-1^ communities along the NMDS axes (stress = 0.14; **Figure 2B**). The AMF communities at ≥ 84 kg N ha^-1^ are associated with higher total N (*r^2^* = 0.42) and soil pH (*r^2^* = 0.41), while the communities ≤ 56 kg N ha^-1^ are associated with high Zn (*r^2^* = 0.38; all *P <* 0.05; **Table S4**). Core type (*R*^2^ = 0.6%, *P* = 0.5) and N treatment × core type (*R*^2^ = 2.9%, *P* = 0.9) did not influence AMF community composition. The AMF ordination axes, fitted to the diazotroph ordination (cores with both datasets only), were not significantly correlated with diazotroph composition (AMF NMDS1: *r*^2^ = 0.13, *P* = 0.220; AMF NMDS2: *r*^2^ = 0.29, *P* = 0.286; **Table S4**). Neither FLNF nor ERH length was correlated with the diazotroph or AMF ordinations (all *P* ≥ 0.098; **Table S4**).

**Figure 2:**
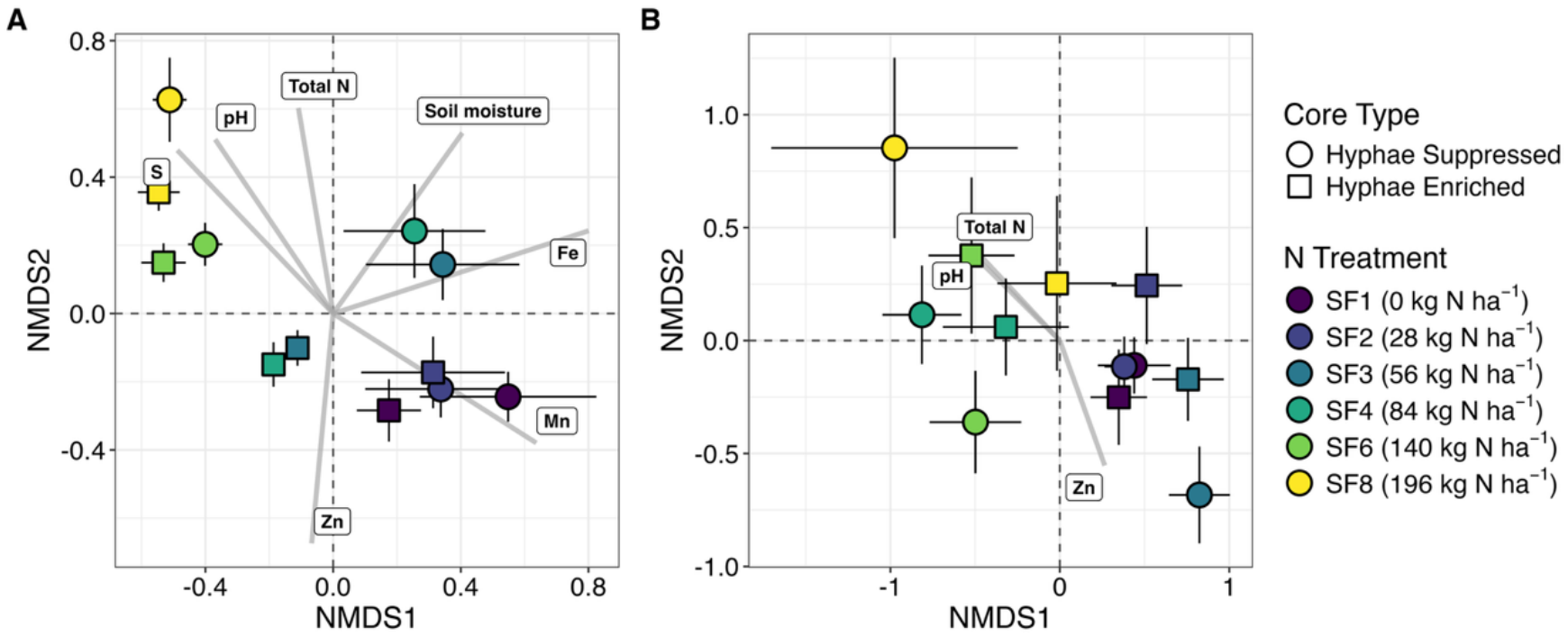
Non-metric multidimensional scaling (NMDS) ordinations of Bray–Curtis dissimilarities for (A) diazotroph (*nifH*) and (B) AMF (LSU) communities, based on relative abundances of rarefied reads (stress = 0.13 and 0.14). Points are mean NMDS scores (± SE) for each N treatment (colour) and core type (shape). Vectors are soil and functional variables significantly correlated with the ordination (p < 0.05). Vector length is proportional to the strength of the correlation. In (A), the first two axes of the AMF ordination were also fitted as variables. The diazotroph ordination includes only cores with AMF data, and two LSU outlier cores were excluded. Vector statistics are given in **Table S4.**

### 3.3 Taxon-specific responses to hyphae across the N-gradient

Across all N treatments 17 diazotroph OTUs were differentially abundant between both core types (DESeq2; *P_adj_ <* 0.05; **Figure 3A**). OTUs with increased abundance in hyphae-enriched cores belonged to *Pseudomonadota* (*Bradyrhizobium* and an unclassified *Rhizobiales* OTU) and *Actinomycetota* (several OTUs from the uncultivated genus *UBA4719*), with log_2_fold changes from 0.4 to 0.8. The largest depletion in hyphae-enriched cores was a *Geobacteraceae* OTU (log_2_ fold change ≈ −4). Smaller depletions were found in OTUs of *Paenibacillus*, *Anaeromyxobacteraceae*, *Holophaga*, *Pseudobacteroides* and *CAIPTY01*, several of which belong to typically anerobic lineages. Unclassified bacterial OTUs responded in both directions. For the AMF communities, 26 ASVs were differentially abundant between both core types (DESeq2; *P_adj_ <* 0.05; **Figure S4**) but the log_2_fold differences were much smaller (|log_2_ fold change| < 0.25). ASVs within *Gigaspora*, *Paraglomus*, *Diversispora* and *Cetraspora* differed in the direction of their response, and single ASVs of *Diversisporaceae*, *Septoglomus* and unclassified *Glomeromycota* were depleted in hyphae-enriched cores. The contrasting, inconsistent differential abundance responses to core type may reflect taxon-specific differences in actively growing AMF hyphae and the residual hyphae already present in field soil at the time of installation.

**Figure 3:**
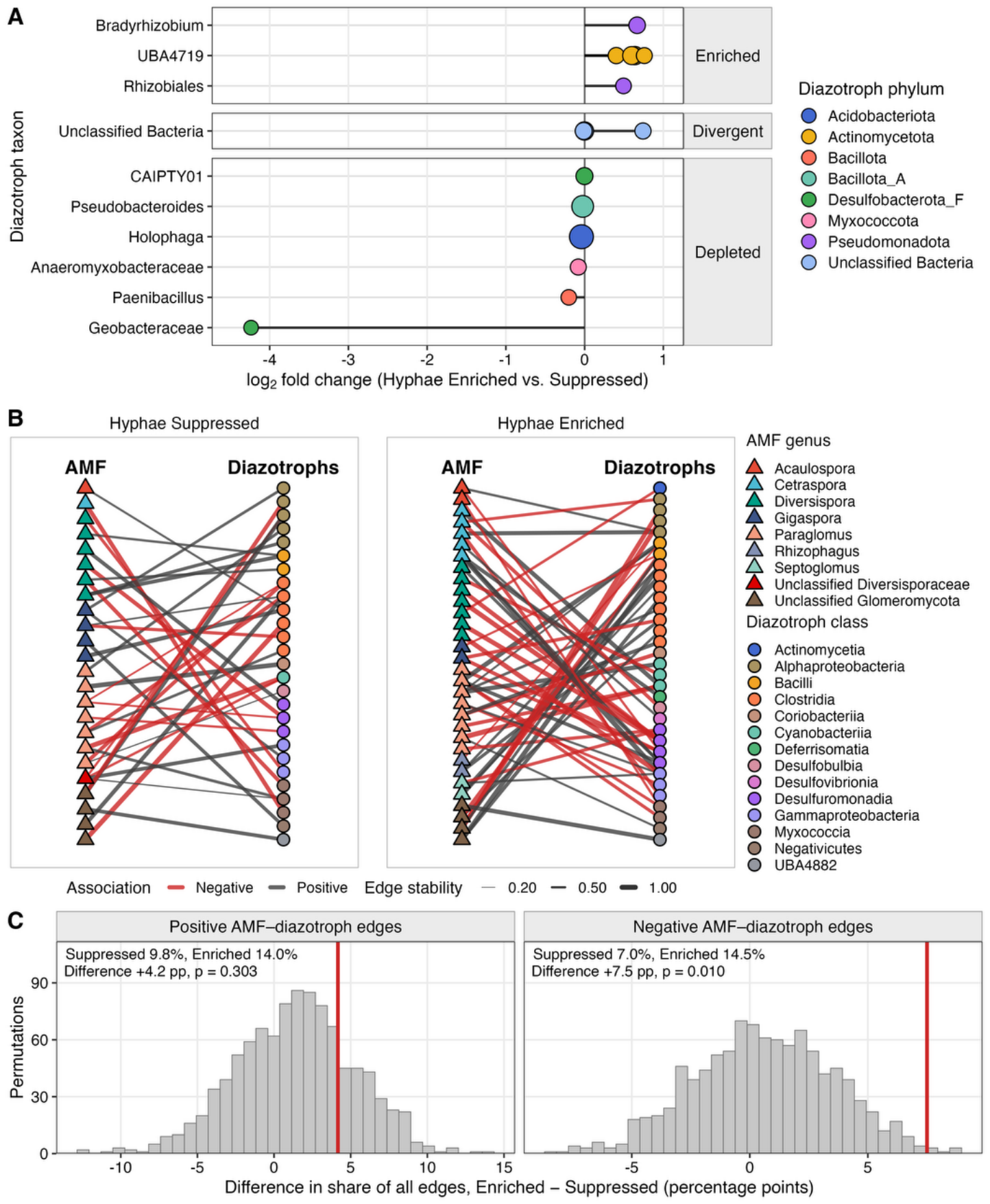
Effects of hyphal access on diazotroph community membership and AMF–diazotroph co-occurrence. **(A)** Diazotroph taxa differentially abundant between hyphae-enriched and hyphae-suppressed cores (DESeq2, adjusted p < 0.05). Size is proportional to −log₁₀(adjusted p), and color indicates phylum. **(B)** AMF–diazotroph associations in co-occurrence networks of hyphae-suppressed and hyphae-enriched cores, pooled across N treatments. Only AMF–diazotroph edges are shown. Triangles are AMF ASVs and circles diazotroph genera. Edge width indicates stability (share of StARS subsamples selecting the edge). Grey edges are positive and red edges negative associations. **(C)** Differences between core types (enriched − suppressed) in the share of all network edges that were positive (left) or negative (right) AMF–diazotroph edges. Histograms show the null distributions from 999 permutations of core-type labels within core pairs, and the red lines mark the observed differences.

Hyphal enrichment shifted AMF–diazotroph co-occurrence toward negative associations but did not change the number of taxa in the networks (**Figure 3B–C**; **Table 1**). Across N treatments, the hyphae-enriched network contained 53 AMF–diazotroph edges (26 positive, 27 negative) and the hyphae-suppressed network 36 (21 positive, 15 negative), with nearly identical numbers of taxa present (difference of −1 taxon, *P* = 0.928). The number of AMF–diazotroph edges did not differ significantly between core types (+17, *P* = 0.130), but these edges made up a larger share of all edges in hyphae-enriched cores (+11.7%, *P* = 0.027; **Table S5**). This difference primarily came from greater negative associations. The share of negative AMF–diazotroph edges doubled in hyphae-enriched cores (0.15 vs. 0.07; *P* = 0.010), and their connectance among the taxa present increased (+3.5 × 10^−3^, *P* = 0.043). Positive AMF–diazotroph edges did not differ in share (0.14 vs. 0.10; *P* = 0.303) or connectance (*P* = 0.506). None of the core-type differences remained significant after Benjamini–Hochberg correction (**Table 1**). Within N groups, core-type differences occurred only at low N (0–28 kg N ha^−1^). There, hyphae-enriched cores had a larger share of AMF–diazotroph edges (+19.6 percentage points, *P* = 0.020), greater AMF–diazotroph connectance (+15.0 × 10^−3^, *P* = 0.011), and more negative AMF–diazotroph associations (share: +11.3 percentage points, *P* = 0.024; connectance: +8.1 × 10^−3^, *P* = 0.014; **Table S5a**). However, no N × core type contrast was significant (all *P* ≥ 0.058; **Table S5a**).

**Table 1.**
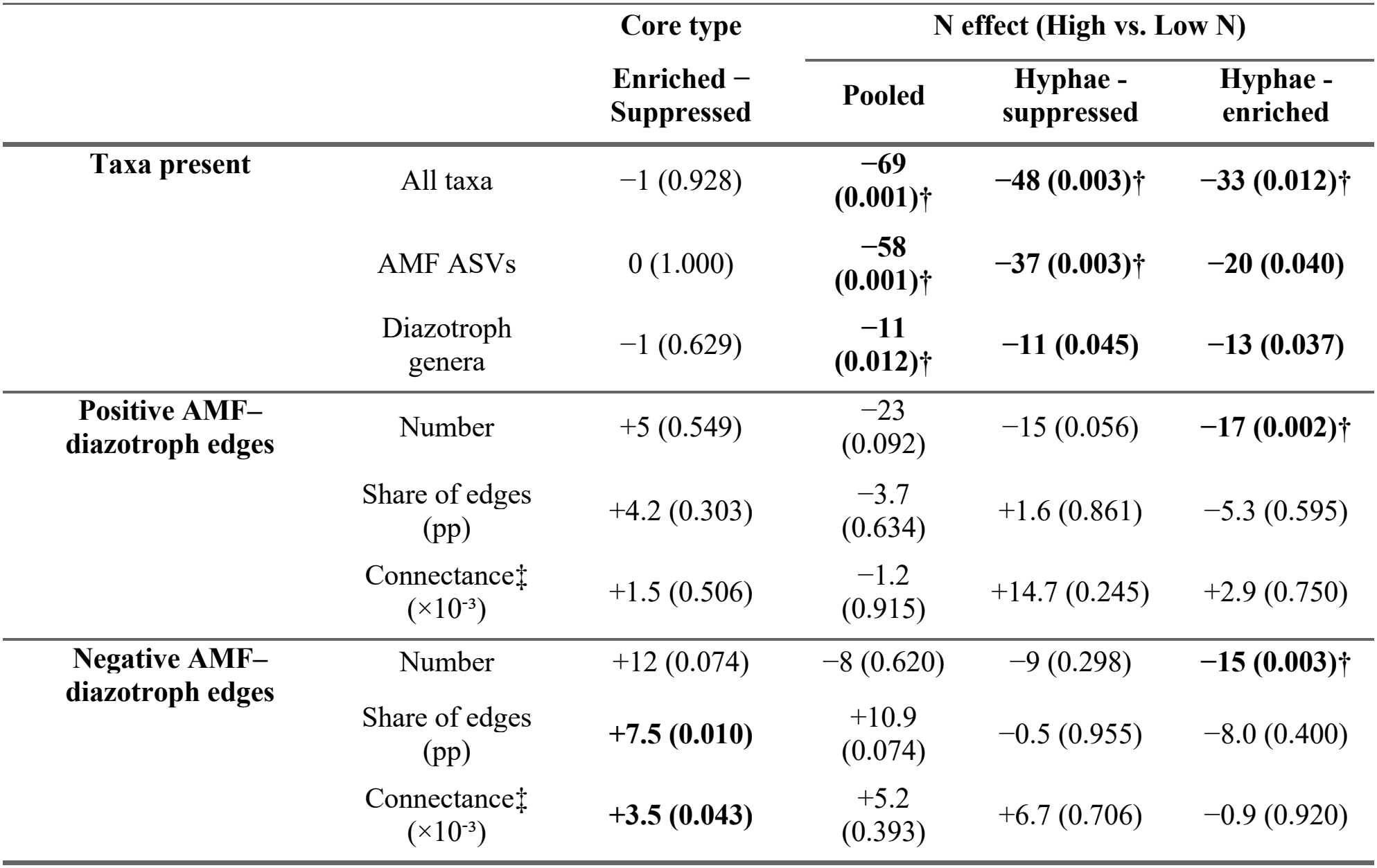
Permutation tests of AMF–diazotroph network metrics describing taxon turnover and positive and negative AMF–diazotroph associations. Values are observed differences in each metric, with permutation p-values in parentheses. Core-type differences compare networks built from each core type across all N levels. N effects compare networks built from Low-N (0–28 kg N ha⁻¹) and High-N (140–196 kg N ha⁻¹) plots, pooled across core types and within each core type. Core-type labels were permuted within core pairs, and N treatments were permuted among plots within blocks (999 permutations). Bold, p < 0.05; †, Benjamini–Hochberg-adjusted p < 0.05 within each column. ‡ AMF–diazotroph edges / (AMF ASVs present × diazotroph genera present). pp, percentage points. All N-effect differences in taxa present remained significant, with the same sign, at equal core counts (Table S5b).

### 3.4 Interactive effects of hyphae and long-term N on diazotroph abundance and cross-domain associations

Most differentially abundant diazotroph and AMF taxa declined with increasing N in both core types (DESeq2 slopes per 20 kg N ha^−1^, adjusted *P* < 0.05; **Figure 4**). In hyphae-suppressed cores, 203 diazotroph OTUs declined and 38 increased with N. In hyphae-enriched cores, 162 declined and 37 increased. The steepest declines were in *Desulfobacterota* (e.g. JACRCG01, *Pseudopelobacteraceae* and *Geobacterales*) and heterocystous *Cyanobacteriota* (*Nostoc* and *Trichormus*), with slopes of about −1.5 to −3 log_2_ fold change per 20 kg N ha^−1^ (**Figure 4A**). OTUs that increased with N belonged mainly to *Pseudomonadota* (*Bradyrhizobium*, *Skermanella*, *Methylobacterium* and unclassified *Alphaproteobacteria*) and *Bacillota* (*Paenibacillus*, *Lachnotalea*, *Lacrimispora* and *Anaerocolumna*). In hyphae-enriched cores; however, several of these groups (*Pseudomonadota*, *Alphaproteobacteria* and *Paenibacillus*) contained OTUs that responded in opposite directions. Most diazotroph OTUs responded similarly to N in both core types and fell close to the 1:1 line (**Figure S5A**). Among OTUs that declined with N in both core types, three OTUs (*CAIPTY01* and two unclassified bacteria) declined significantly more steeply in hyphae-enriched cores (*P_adj_* < 0.05), but no diazotroph OTU declined more steeply in hyphae-suppressed cores. For AMF, 56 ASVs declined and 3 increased with N in hyphae-suppressed cores, and 46 declined and 11 increased in hyphae-enriched cores (**Figure 4B**). *Cetraspora* and *Paraglomus* ASVs showed the steepest and most consistent declines. *Diversispora* ASVs responded in both directions and included most of the AMF ASVs that increased with N. In hyphae enriched cores, single ASVs of *Dominikia*, *Septoglomus* and an unclassified *Glomeromycota* also increased with N.

**Figure 4:**
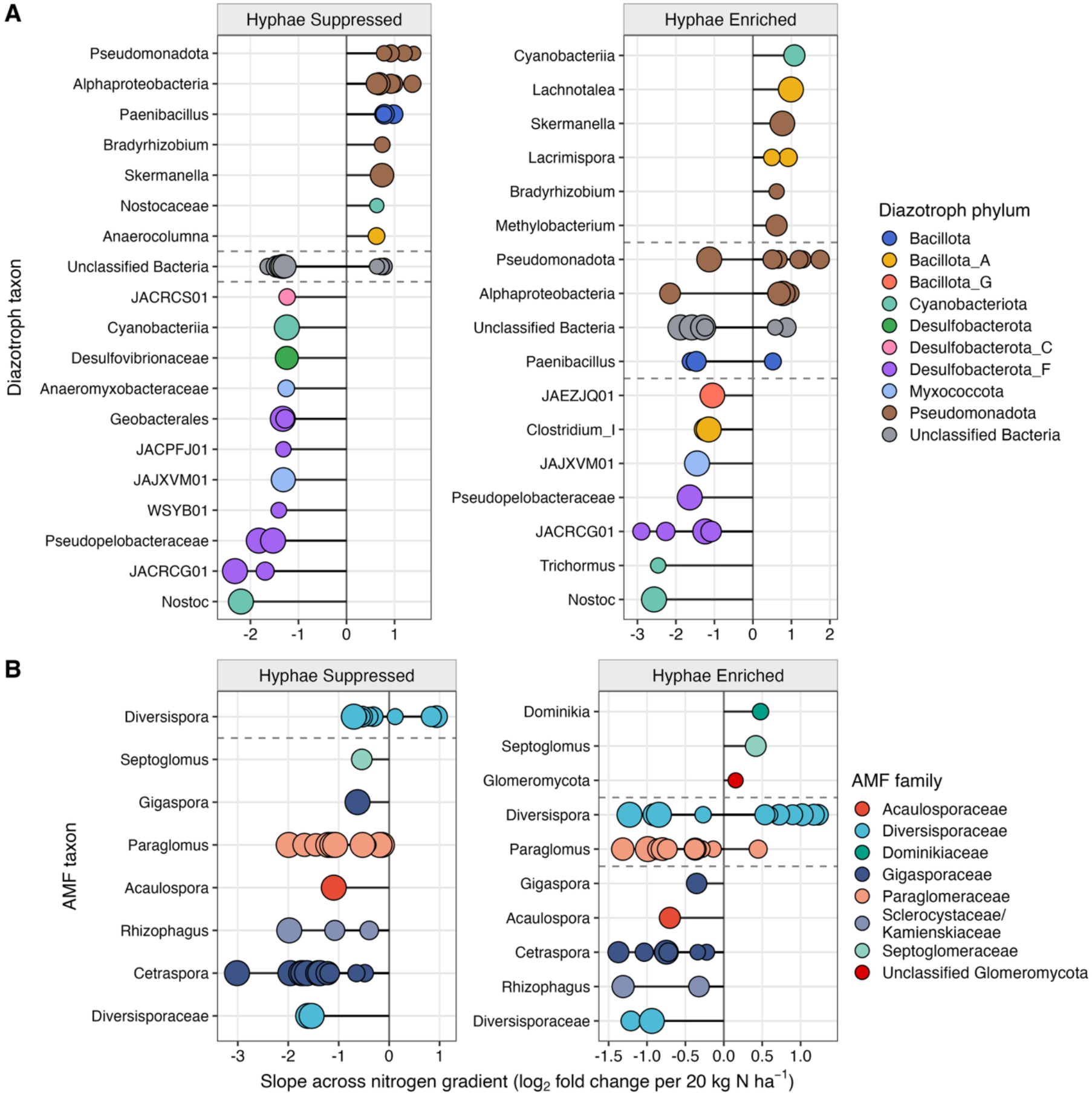
Diazotroph (A) and AMF (B) taxa with significant responses to N fertilization within hyphae-suppressed and hyphae-enriched cores. Responses are DESeq2 slopes (shrunken log₂ fold change per 20 kg N ha⁻¹), with N rate treated as continuous. Size is proportional to −log₁₀(adjusted p). Shown are the 20 strongest positive and 20 strongest negative responders per core type (P_adj_ < 0.05). Diazotroph OTUs are colored by phylum and AMF ASVs by family. Taxa are labelled at the lowest classified rank, with OTUs or ASVs that share a label plotted on one row. Dashed lines separate taxa that increased, decreased, or responded divergently (OTUs or ASVs of the same taxon with opposite signs).

Long-term N reduced the number of taxa in AMF–diazotroph networks, mostly by filtering AMF species (**Figure 5**; **Table 1**). With core types pooled, high-N networks contained 69 fewer taxa than low-N networks (*P* = 0.001): 58 fewer AMF ASVs (*P* = 0.001) and 11 fewer diazotroph genera (*P* = 0.012). Taxa also declined from low to high N within each core type (hyphae-suppressed: −48 taxa, *P* = 0.003; hyphae-enriched: −33 taxa, *P* = 0.012), and all of these differences remained when every N group was subsampled to the same number of cores (**Figure 5B**; **Table S5b**). At intermediate N (56 kg N ha^-1^ – 84 kg N ha^-1^), hyphae-suppressed networks had already lost most of their AMF ASVs relative to low N (−33 ASVs, *P* = 0.005), whereas hyphae-enriched networks had not (−5 ASVs, *P* = 0.664; **Figure 5B**), but this difference between core types was not significant from randomly subsampled networks (N × core type: +28 ASVs, *P* = 0.058; **Table S5a**). AMF–diazotroph associations declined with N, but only significantly within hyphae-enriched cores (**Figure 5A, C**). In hyphae-enriched cores, AMF–diazotroph edges fell from 37 at low N to 12 at intermediate N (*P* = 0.003) and 5 at high N (*P* = 0.001), with similar losses of positive (−12 and −17 edges; *P* = 0.011 and 0.002) and negative edges (−13 and −15 edges; *P* = 0.007 and 0.003; **Table S5b**). In hyphae-suppressed cores, AMF–diazotroph edges fell from 30 at low N to 4 and 6 at intermediate and high N, but these declines were not significant (*P* = 0.073 and 0.105). With core types pooled, N had no significant effect on AMF–diazotroph edges (*P* ≥ 0.092; **Table 1**; **Figure S6B**). AMF–diazotroph connectance among the taxa present, and the share of all edges that were AMF–diazotroph edges, did not change with N in either core type (all *P* ≥ 0.24; **Figure 5C**; **Table S5b**). Thus, loss of AMF–diazotroph associations at high N therefore reflects the loss of taxa through N-mediated species turnover rather than fewer associations among the taxa that persisted.

**Figure 5:**
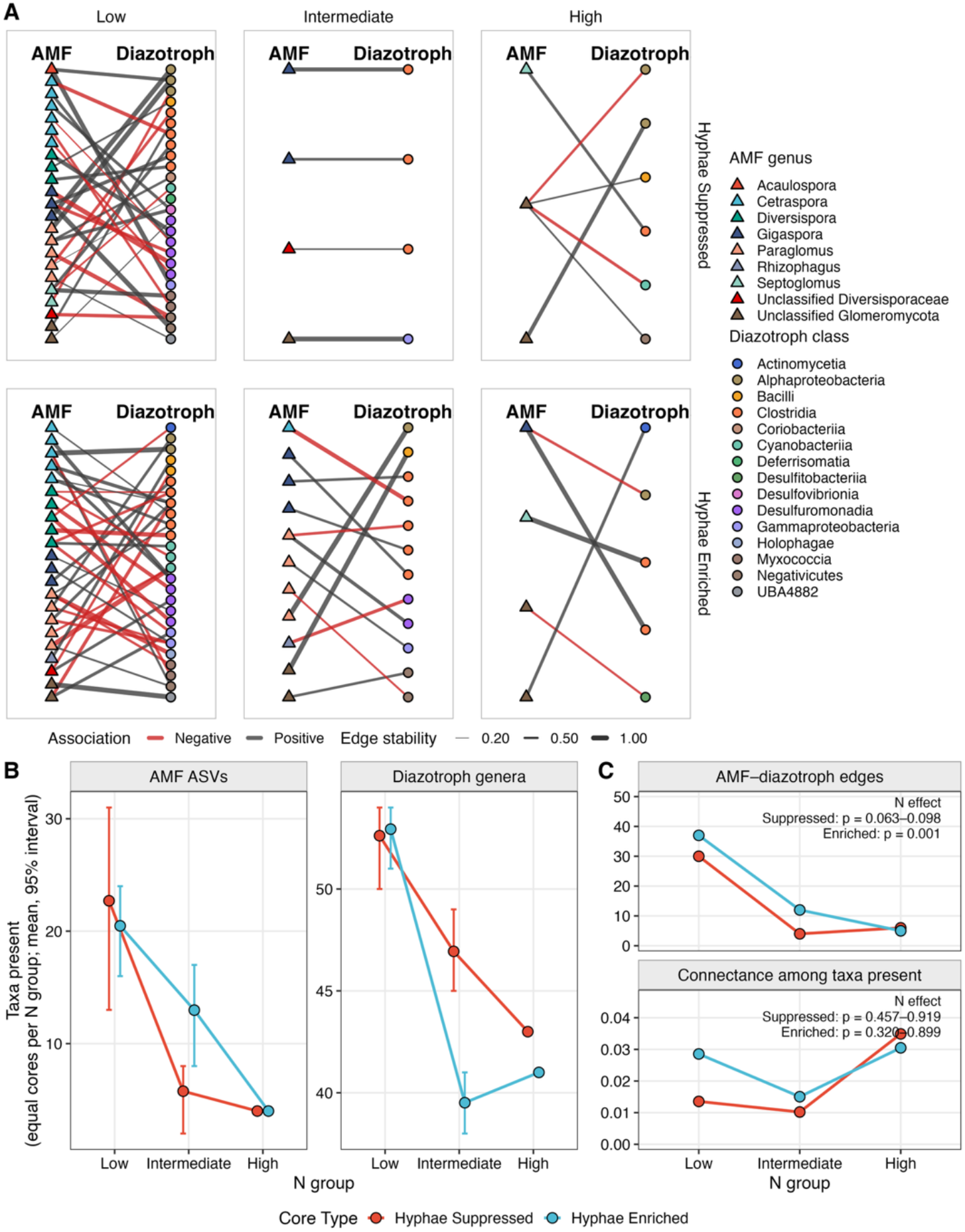
Effects of N fertilization on AMF–diazotroph co-occurrence networks. **(A)** AMF–diazotroph associations in networks built separately for each N group (Low, 0–28; Intermediate, 56–84; High, 140–196 kg N ha⁻¹) and core type. Only AMF–diazotroph edges are shown. Triangles are AMF ASVs, colored by genus, and circles diazotroph genera, colored by class. Edge width indicates stability (share of StARS subsamples selecting the edge). Grey edges are positive and red edges negative associations. **(B)** Number of AMF ASVs and diazotroph genera present in each network (detected in ≥ 3 cores), with every N group subsampled to the smallest group’s number of cores within each core type. Points are means and error bars 95% intervals across 999 subsamples. The High-N group, the smallest in both core types, was not subsampled and so has no interval. **(C)** Number of AMF–diazotroph edges (top), and AMF–diazotroph connectance among the taxa present in each network. Labels give the range of permutation p-values for the N contrasts within each core type, with N treatments permuted among plots within blocks (999 permutations).

Stable, positive AMF–diazotroph associations were concentrated in low-N networks: 8 of the 15 strongest associations were detected in low-N networks, compared with 4 in intermediate-N and 3 in high-N networks (**Table 2**). Most low-N associations occurred in hyphae-suppressed cores (6 of 8), whereas associations at intermediate and high N were split more evenly between core types. Five associations were selected in every StARS subsample (edge stability = 1.00), including *Cetraspora*–*Xanthobacter* and unclassified *Glomeromycota*–*JAAYHS01* in low-N hyphae-enriched cores, *Paraglomus*–*Skermanella* in low-N hyphae-suppressed cores, *Paraglomus*–*Azospirillum* in intermediate-N hyphae-enriched cores, and *Septoglomus*–*Lachnotalea* in high-N hyphae-enriched cores. No AMF–diazotroph genus pair was detected in more than one network. However, several genera formed stable associations with different partners in different networks. *Gigaspora* and unclassified *Glomeromycota* each associated with four different diazotroph genera across three or four networks. Among diazotrophs, *Azospirillum*, *Xanthobacter* and *Janthinobacterium* each associated with two different AMF genera in networks from different N groups.

**Table 2:**
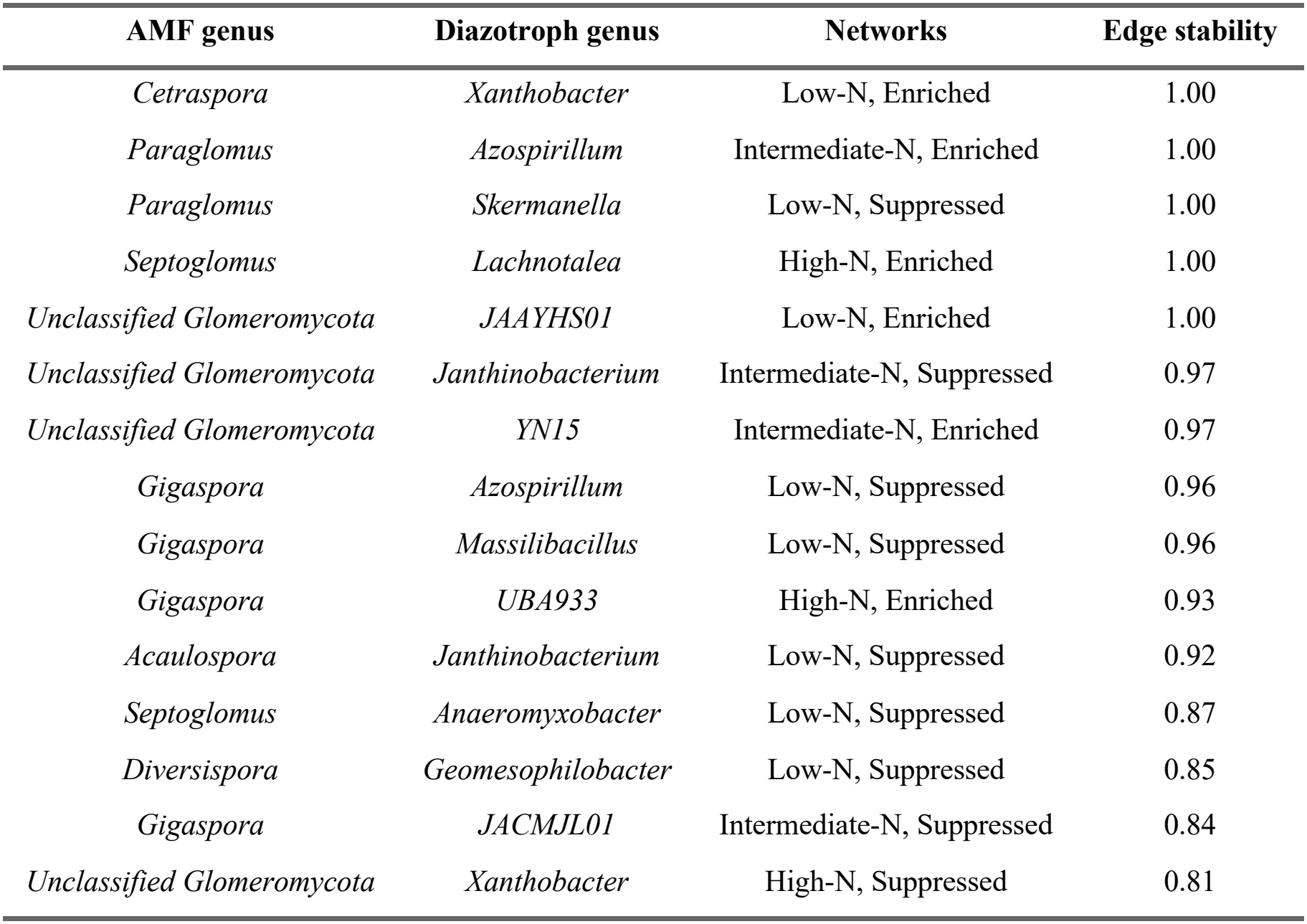
Stable (selected in ≥ 50% of StARS subsamples), positive AMF–diazotroph edges in the six N group × core type networks, summarized by AMF genus and diazotroph genus. Networks: N group (Low, 0–28; Intermediate, 56–84; High, 140–196 kg N ha⁻¹) and core type in which the link was detected. Edge stability: highest share of StARS subsamples selecting the edge. Ranked by number of networks, then stability. The 15 strongest associations are shown (full list in the Supplementary data).

| **AMF genus** | **Diazotroph genus** | **Networks** | **Edge stability** |
|---|---|---|---|
| *Cetraspora* | *Xanthobacter* | Low-N, Enriched | 1.00 |
| *Paraglomus* | *Azospirillum* | Intermediate-N, Enriched | 1.00 |
| *Paraglomus* | *Skermanella* | Low-N, Suppressed | 1.00 |
| *Septoglomus* | *Lachnotalea* | High-N, Enriched | 1.00 |
| *Unclassified Glomeromycota* | *JAAYHS01* | Low-N, Enriched | 1.00 |
| *Unclassified Glomeromycota* | *Janthinobacterium* | Intermediate-N, Suppressed | 0.97 |
| *Unclassified Glomeromycota* | *YN15* | Intermediate-N, Enriched | 0.97 |
| *Gigaspora* | *Azospirillum* | Low-N, Suppressed | 0.96 |
| *Gigaspora* | *Massilibacillus* | Low-N, Suppressed | 0.96 |
| *Gigaspora* | *UBA933* | High-N, Enriched | 0.93 |
| *Acaulospora* | *Janthinobacterium* | Low-N, Suppressed | 0.92 |
| *Septoglomus* | *Anaeromyxobacter* | Low-N, Suppressed | 0.87 |
| *Diversispora* | *Geomesophilobacter* | Low-N, Suppressed | 0.85 |
| *Gigaspora* | *JACMJL01* | Intermediate-N, Suppressed | 0.84 |
| *Unclassified Glomeromycota* | *Xanthobacter* | High-N, Suppressed | 0.81 |

### 3.5 Diazotroph subsets and their relationship with free-living N-fixation (FLNF) potential

Overall, neither variation in diazotroph alpha diversity (Hill number: q=1) nor ERH-length predicted FLNF potential (ERH: F_1,107.2_=0.81, *P =* 0.4; Hill Number: F_1,106.7_=0.03, *P =* 0.9). Diazotroph community subsets defined based on their responses to hyphae, N treatment, or by their positive associations with AMF ASVs also failed to predict variation in FLNF potential. First, the summed relative abundance of diazotroph OTUs that were more abundant in hyphae-enriched cores did not predict FLNF (F_1,108.7_=0.03, *P* = 0.9). Second, the summed relative abundance of the three diazotroph OTUs that declined more steeply with N in hyphae-enriched cores was also unrelated FLNF (F_1,113.9_=1.3, *P =* 0.3). The corresponding Spearman correlation, reported for description only because cores are not independent, was also not significant (*rho =* 0.16, *P =* 0.38; **Figure S5B**). Third, the relative abundance of diazotroph genera in stable, positive AMF-diazotroph associations did not predict FLNF for any of the six N-group × core type networks. This held both across all cores, after accounting for N treatment and core type (all *P_adj_* ≥ 0.09), and within each network’s own cores (all *P_adj_* ≥ 0.36; **Figure S7**).

## 4.0 Discussion

### 4.1 Diazotrophs respond across the N gradient, but AMF only in high-N, limed soils

Long-term N reduced diversity and shifted composition in both guilds, but at different points along the gradient. Diazotroph diversity declined 30% across the gradient and was already lower in unlimed fertilized plots, with diversity in unfertilized plots 18% higher than in unlimed and 32% higher than in limed plots (**Figure 1A**); diazotroph communities separated mainly between low-N (0–28 kg N ha⁻¹) and high-N (140–196 kg N ha⁻¹) plots (**Figure 2A**). In contrast, AMF diversity did not differ between unfertilized and unlimed fertilized plots (*P* = 0.94) but was 157% higher in unfertilized than in limed plots (**Figure 1B**), AMF composition shifted at 84 kg N ha⁻¹ (**Figure 2B**), and ERH differed only between unfertilized and limed plots (**Figure 1D**). These results partially support our hypothesis: AMF responded more strongly than diazotrophs, but at a threshold confined to high-N, limed plots rather than a graded decline. This difference may reflect each guild’s differential dependence on plant-derived C. Both guilds experience the same N environment and can be filtered by fertilizer-driven changes in soil chemistry (Egerton-Warburton et al., 2007; Fan et al., 2019; Williams et al., 2017; Zhou et al., 2021), but AMF are obligate symbionts whose persistence also depends on plant-C investment, which declines once nutrients no longer limit plant growth (Johnson, 2010; Treseder, 2004). Here, switchgrass yield plateaued between 56 and 84 kg N ha^-1^ (**Figure S2**), so additions above this point represent surplus N, consistent with evidence from the same gradient that inorganic N replaced AMF-supplied N to switchgrass (Jach-Smith and Jackson, 2020). Consequently, switchgrass may reduce C allocation to AMF at or above 84 kg N ha^-1^, favoring taxa tolerant to low plant-C and nutrient enriched conditions.

Without a host to buffer them, diazotrophs face fertilization directly, and shifts in their composition indicate which traits were most sensitive to N. Between 162 and 203 diazotroph OTUs (depending on core type) declined in relative abundance with increasing N (**Figure 4A**), many belonging to *Desulfobacterota* (*Geobacterales*, *Pseudopelobacteraceae*). Fan et al. (2019) reported similar losses of *Geobacter*-type diazotrophs after decades of fertilization and proposed that these oligotrophs, with limited capacity to downregulate nitrogenase, are outcompeted under high N. In addition, nitrate supplied by UAN, directly and through nitrification, may have displaced Fe(III) as the preferred electron acceptor in anoxic microsites (Keiluweit et al., 2017), suppressing Fe(III) reduction (Finneran et al., 2002; Matocha & Coyne, 2007) and the Fe(III)-reducing taxa that depend on it (Chen et al., 2021). In contrast, 37–38 OTUs increased with N, mostly Pseudomonadota (*Bradyrhizobium*, *Skermanella*, *Methylobacterium*) and Bacillota (*Paenibacillus*). These largely facultative, copiotrophic fixers can repress nitrogenase when N is available, resembling the fertilization winners identified by Fan et al. (2019) and the broader enrichment of copiotrophs under long-term N (Dai et al., 2018). AMF showed a similar filtering response: most ASVs declined with N, whereas several *Diversispora* ASVs increased (**Figure 4B**). Diversisporaceae preferentially associate with soil rather than roots (Odriozola et al., 2026), but why this strategy was favored under high N, where liming also raised soil pH and (marginally) available P (**Figure S3**), is unclear.

In this experiment, the liming of plots receiving ≥84 kg N ha⁻¹ to counter acidification confounds high-N responses. Nested within the N-gradient are two different liming regimes (**Table S3**; **Figure S3**): slightly acidified unlimed plots (28–56 kg N ha⁻¹) and neutralized, cation-enriched limed plots (84–196 kg N ha⁻¹). Community composition in high-N plots for both guilds (AMF, diazotroph) correlated with soil properties that differed mainly in limed plots, including pH, S and total N for diazotroph communities and pH and total N for AMF communities (**Tables S3–S4**). Soil pH is often the strongest driver of microbial community composition under long-term fertilization (Fan et al., 2019; Zhou et al., 2021) and a primary niche axis for AMF (Dumbrell et al., 2010). Liming alone can restructure both guilds. In long-term trials, liming combined with N reduced diazotroph diversity more than N alone (Lin et al., 2018), and liming reduced AMF diversity (Guo et al., 2012). Two observations nonetheless suggest that high-N also contributed to these compositional changes. First, diazotroph diversity was already lower in unlimed fertilized plots, indicating an N effect independent of liming. Second, AMF responses did not scale with lime dose: ERH was lowest at the lowest lime rate (84 kg N ha⁻¹), and AMF diversity was no lower at 196 than at 140 kg N ha⁻¹. Liming also raised pH only modestly relative to unfertilized plots (+0.18 units), within the range over which AMF colonization is insensitive to soil pH (Wang et al., 1993). Because liming routinely accompanies N fertilization to sustain crop productivity (Guo et al., 2010; Goulding, 2016), our limed plots represent a realistic high-input system, but the effects of N and liming cannot be fully separated here.

### 4.2 Hyphal access altered the soil microhabitat and interactively influenced diazotrophs at intermediate N levels

Hyphal access, manipulated by core type, acted as a modest secondary filter on diazotroph communities (core type R² ≈ 2%; core × N ≈ 3.4%), and the taxa it favored and excluded point to changes in water and oxygen as well as C supply. Hyphae-enriched cores had about twice the ERH length of hyphae-suppressed cores (1024 vs. 469 mm g⁻¹ soil), were 14.5% drier, contained 8% more SOM, and had less extractable Fe and Mn (**Table S2**; **Figure S3**). Diazotrophs enriched in these cores included *Bradyrhizobium*, unclassified *Rhizobiales*, and *Actinomycetota* UBA4719 (**Figure 3A**), lineages previously associated with AMF hyphosphere communities (Emmett et al., 2021; Kakouridis et al., 2024; Wang et al., 2022), consistent with greater hyphal C inputs. In contrast, anaerobic lineages, including *Geobacteraceae*, were depleted. Because AMF hyphae transport soil water (Kakouridis et al., 2022) and influence aggregation and water repellency (Rillig & Mummey, 2006; Rillig et al., 2010), high ERH may create a drier, more oxic microhabitat, consistent with the lower Fe and Mn in these cores. Both core types were wetter than the surround field soil, however, likely because they excluded root water uptake. Within this shared artifact, hyphae-enriched cores were consistently drier and less reduced than hyphae-suppressed cores and closer to field conditions, consistent with hyphal water uptake. While we cannot fully separate this effect from slower drainage through finer 0.45 µm mesh, the graded pattern (field soil < hyphae-enriched cores < hyphae-suppressed cores) indicates that hyphal access is contributing to adjacent soil conditions. Regardless, hyphal access and N fertilization influences the same diazotroph niche: Fe(III)-reducing lineages lost under high N were also those depleted in hyphae-enriched cores. These results partially support our hypothesis. Hyphal access altered diazotroph composition and had no effect at high N, but rather than declining from low N, the effect was strongest at intermediate N (56–84 kg N ha⁻¹) (**Figure 2A**). This was not because hyphae altered the soil more at these N levels: core type differences in moisture, SOM, Fe and Mn were consistent across the gradient (**Table S2**). Instead, N appears to modulate how diazotrophs respond to the same microhabitat contrast. One explanation is that at low N, nitrate is too scarce to constrain Fe(III) reducers in either core type, whereas at intermediate N, nitrate may be rapidly depleted in wetter, hyphae-suppressed cores, allowing Fe(III) reduction to resume (Matocha & Coyne, 2007). At high N, nitrate supply and liming likely override the microhabitat contrast altogether.

### 4.3 Long-term N removes potential AMF-diazotroph partners rather than weakening associations among remaining taxa

Both hyphal access and long-term N altered AMF–diazotroph co-occurrence networks, but in different ways. Hyphae-enriched networks had a larger share of AMF–diazotroph edges (+11.7%*; P* = 0.027) without a change in the number of taxa in the network *(P* = 0.928), an increase driven by a higher share of negative edges (+7.5 %, *P* = 0.010) and greater connectance (+3.5 %, *P* = 0.043; **Figure 3B–C**; **Table 1**). This increase was consistent significant under low-N conditions (**Table S5**), mirroring the effects of core type on soil moisture, Fe and Mn (**Table S2**). We predicted that hyphal access would strengthen AMF–diazotroph associations, but the predominance of negative edges suggests that these associations largely reflect opposing responses to the hyphal microhabitat rather than direct interactions through C-exudation or competition. Co-occurrence networks cannot distinguish interactions from contrasting habitat preferences (Röttjers & Faust, 2018; Blanchet et al., 2020), and most diazotrophs negatively associated with AMF belonged to the anaerobic lineages depleted in drier, more oxic hyphae-enriched cores (**Figure 3A; Figure S6A**). Although direct antagonism cannot be excluded and has been previously confirmed between AMF and other bacteria (Faghihinia et al., 2024; Sun et al., 2023; Storer et al., 2018), the negative associations are likely due to hyphae altering the soil microhabitat rather than competition itself.

In contrast, long-term N reshaped AMF–diazotroph networks by removing taxa rather than changing how the remaining taxa were associated. High-N networks contained 69 fewer taxa than low-N networks, mostly AMF (−58 ASVs vs. −11 diazotroph genera), and these losses occurred within both core types and persisted when N groups were subsampled to equal numbers of cores (**Figure 5**; **Table 1**; **Table S5b**). This agrees with earlier work on the same N gradient, where bacteria–fungal network associations were weaker at 196 than at 56 and 0 kg N ha⁻¹ (Li et al., 2021), and with N-driven losses of AMF taxa and their associations in plant–AMF (Lu et al., 2022) and AMF–bacteria networks (Yang et al., 2025; Xu et al., 2026). Yet AMF–diazotroph connectance among the taxa present, and the share of all edges that were AMF–diazotroph edges, did not change with N in either core type. Because network change can arise from species turnover or from rewiring of associations among shared taxa (Poisot et al., 2012), this suggests that fewer edges reflected fewer partners rather than weaker or rewired associations among taxa. This is consistent with our expectation that long-term N would restructure networks through partner loss, and with the stronger N sensitivity of AMF diversity. Interestingly, hyphal access may also have delayed this loss at intermediate N, where hyphae-suppressed networks had already lost most of their AMF ASVs, but hyphae-enriched networks had not (N × core type, P = 0.058).

### 4.4 FLNF responds to fertilization and hyphal access independently of diazotroph composition

FLNF potential tracked fertilization status rather than the compositional changes produced by long-term N or hyphal access, supporting our alternative hypothesis that diazotroph N-fixation would be decoupled from composition under standardized incubation conditions. FLNF potential was 3.3-fold lower in all fertilized plots than in unfertilized plots and did not differ between unlimed (28–56 kg N ha⁻¹) and limed (84–196 kg N ha⁻¹) plots (**Figure 1C**), so liming cannot explain this response. FLNF also responded at a lower N rate than diazotroph composition, which separated mainly between low- and high-N plots (**Figure 2A**), and no compositional variable predicted FLNF, including diversity, ERH, hyphae-enriched OTUs, OTUs that declined more steeply with N in hyphae-enriched cores, or AMF-associated genera. Because FLNF declined with any fertilization rather than with N rate, and the assay supplied labile C, this decline more likely reflects N-mediated regulation of nitrogenase than a loss of fixing taxa (Dixon & Kahn, 2004). Root exclusion from in-growth cores may have contributed to this response because without plant N uptake, mineral N and nitrification can increase (Ross et al., 2001; Sorensen et al., 2016). Hyphal access also affected FLNF, which was 49% higher in hyphae-suppressed cores (*P* = 0.02). This effect was not explained by core-associated taxa; however, and it is opposite to what N repression alone would predict. Instead, higher FLNF in hyphae-suppressed cores likely reflects properties of the diazotroph community that our composition-based metrics did not capture. Because FLNF potential was measured at a common water content (65% WHC) with added C, differences between core types are unlikely to reflect moisture or C availability during the assay. Instead, they point to conditions carried over from the field. Diazotrophs from wetter, more reduced microsites may have entered the assay in a different physiological state, for example with nitrogenase already expressed or less exposed to O₂-inhibition. Alternatively, these microsites may have supported a larger diazotroph population or more *nifH* gene copies. Because amplicon sequencing measures relative abundance, such changes would not appear in our diversity or composition metrics. Quantifying *nifH* gene and transcript abundance alongside composition would help distinguish these explanations. These results agree with studies reporting weak links between diazotroph community metrics and FLNF (Kristy et al., 2025; Smercina et al., 2020, 2021; Vázquez et al., 2026). Studies spanning three to four decades of fertilization have linked lower FLNF to the loss of specific diazotroph lineages (Fan et al., 2019; Zhou et al., 2023), so compositional constraints on fixation may emerge after longer community turnover. Ultimately, FLNF potential reflected the conditions diazotrophs experienced, N availability and the hyphal microhabitat, rather than which diazotrophs were present.

### 4.5 Conclusions

After 16 years of N fertilization, AMF and diazotroph communities responded along different trajectories. Diazotroph diversity and composition responded across the N gradient, whereas AMF responded mainly in high-N, limed plots, consistent with host plants buffering AMF until N supply exceeds demand, although N and liming effects could not be fully separated. Hyphal enrichment acted as a modest secondary filter, associated with drier, more oxic microhabitats that, like high N, depleted anaerobic Fe(III)-reducing diazotrophs. In AMF–diazotroph networks, hyphae increased negative associations that likely reflected opposing habitat preferences, whereas long-term N removed potential partners, mostly AMF, without changing how the remaining taxa were associated. Despite these compositional shifts, FLNF potential declined with any fertilization and was higher in hyphae suppressed cores regardless of community composition, suggesting that N availability and microhabitat conditions regulated diazotroph activity more than community membership. Because co-occurrence networks cannot distinguish interactions from shared habitat preferences and our FLNF assay was conducted under C-replete conditions, whether AMF hyphae directly exchange C for diazotroph-fixed N remains unresolved. In situ dual labeling with ¹³CO₂ and ¹⁵N₂, combined with NanoSIMS, could test whether hyphal C supports diazotroph activity and fixed N reaches hyphae and their host.

## Acknowledgments

Support for this research was provided by the Great Lakes Bioenergy Research Center, U.S. Department of Energy, Office of Science, Biological and Environmental Research Program under Award Number DE-SC0018409 and in part by the National Science Foundation Long-term Ecological Research Program (DEB 2224712) at the Kellogg Biological Station. Support for BK was provided by the National Science Foundation Graduate Research Fellowship. This is Kellogg Biological Station Contribution number 2452. We would like to thank Caitlin Broderick and Premchand Maisnam for fieldwork support and sample processing, as well as Sven Bohm, Kevin Kahmark, and Stacey VanderWulp for field site logistics and data integration. The data presented herein were acquired, in part, using instrumentation in the Genomics Core (RRID:SCR_012406), supported by Michigan State University’s Office of Research & Innovation. We would also like to thank the Stable Isotope Core Facility at Michigan State University for their services and expertise.

## Supplemental Material

**Table S1:**
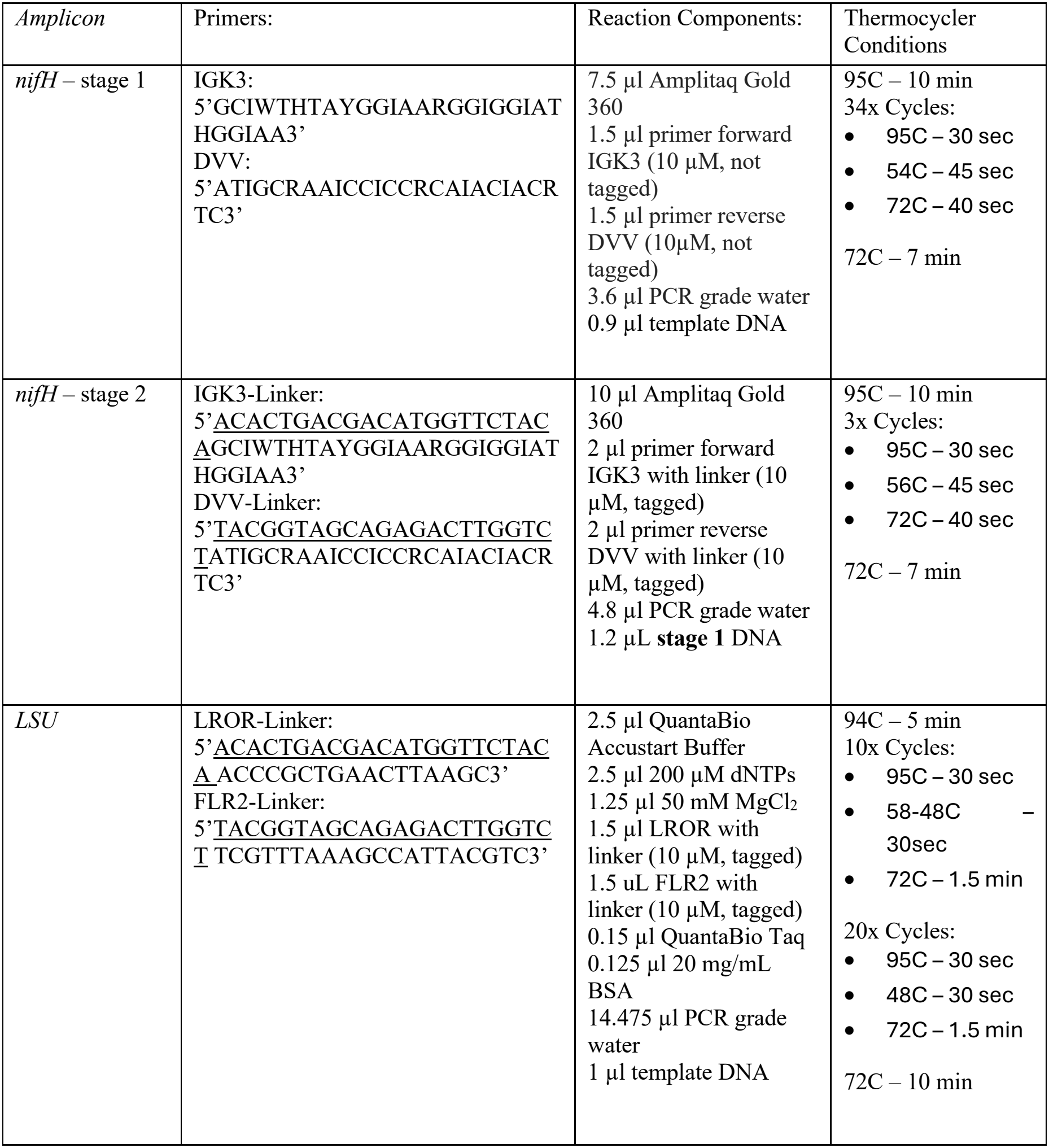
Primers and PCR reaction components.

**Table S2:**
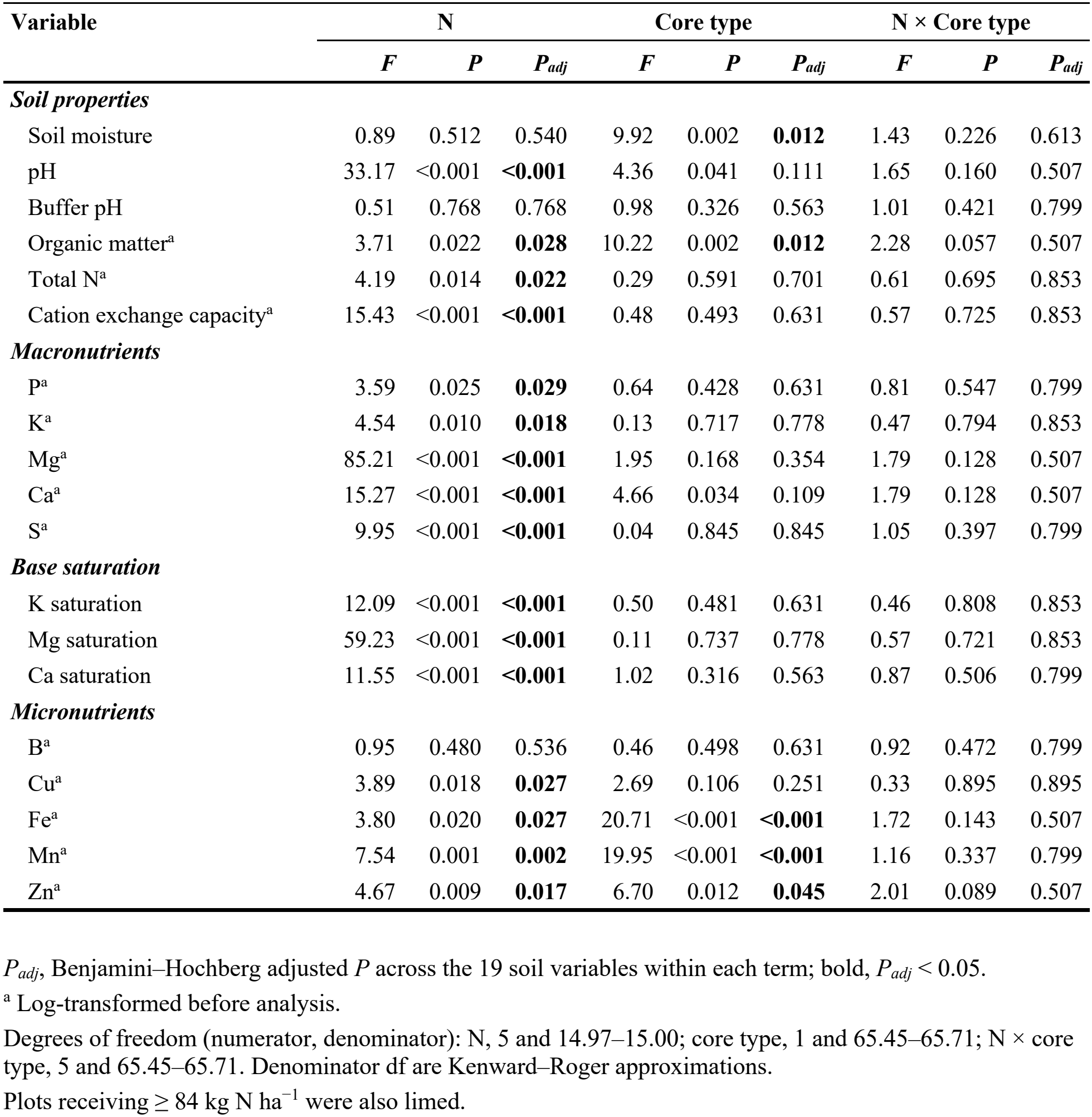
Effects of N treatment, core type and their interaction on soil properties in hyphae-suppressed and hyphae-enriched in-growth cores. Kenward–Roger Type II F tests from linear mixed models with N treatment, core type, their interaction and block as fixed effects, and random intercepts for plot and core pair.

**Table S3:**
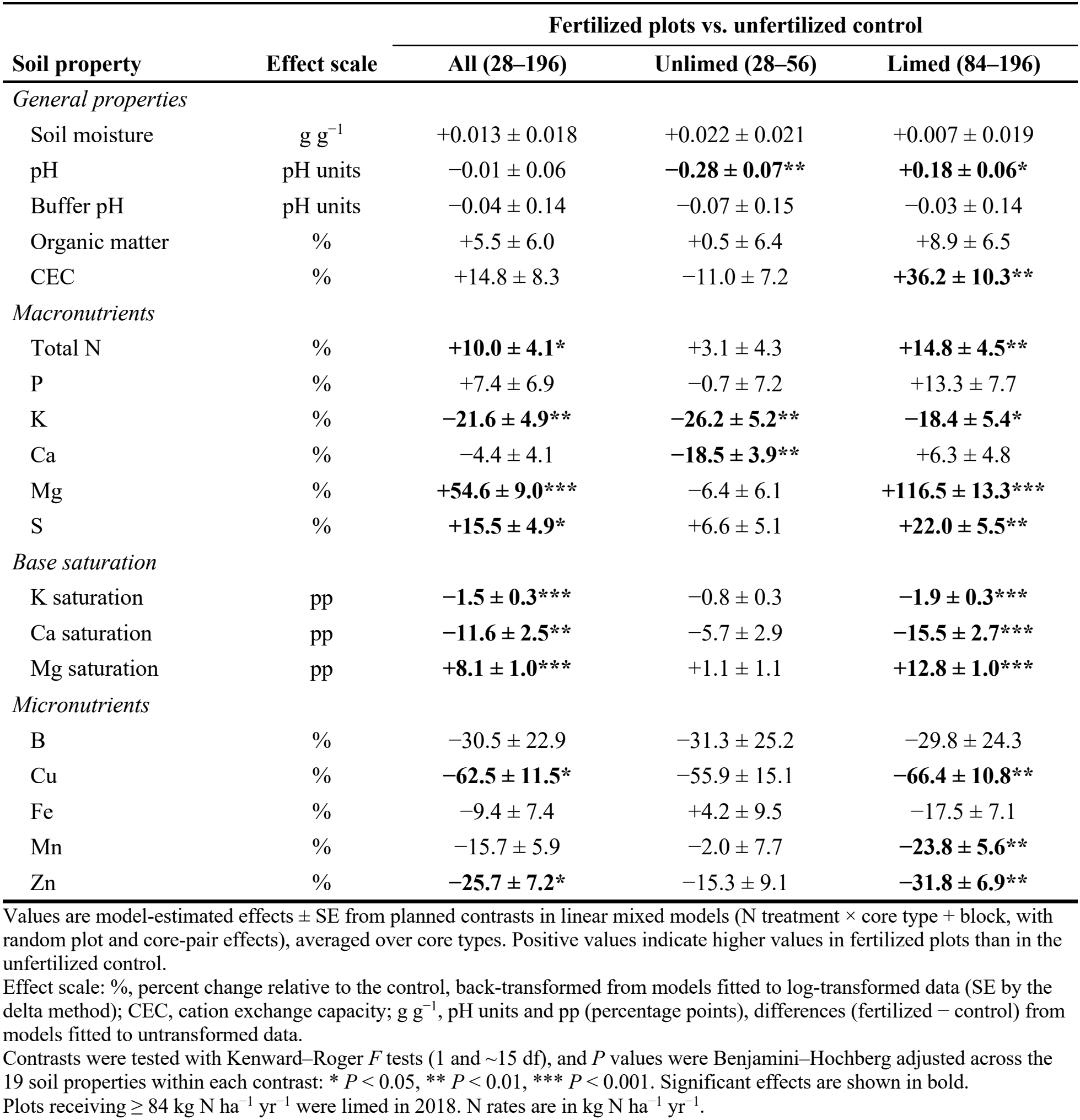
Soil properties of fertilized plots relative to the unfertilized control, for all fertilized plots and separately for unlimed (28–56 kg N ha^−1^) and limed (84–196 kg N ha^−1^) fertilized plots.

**Table S4:**
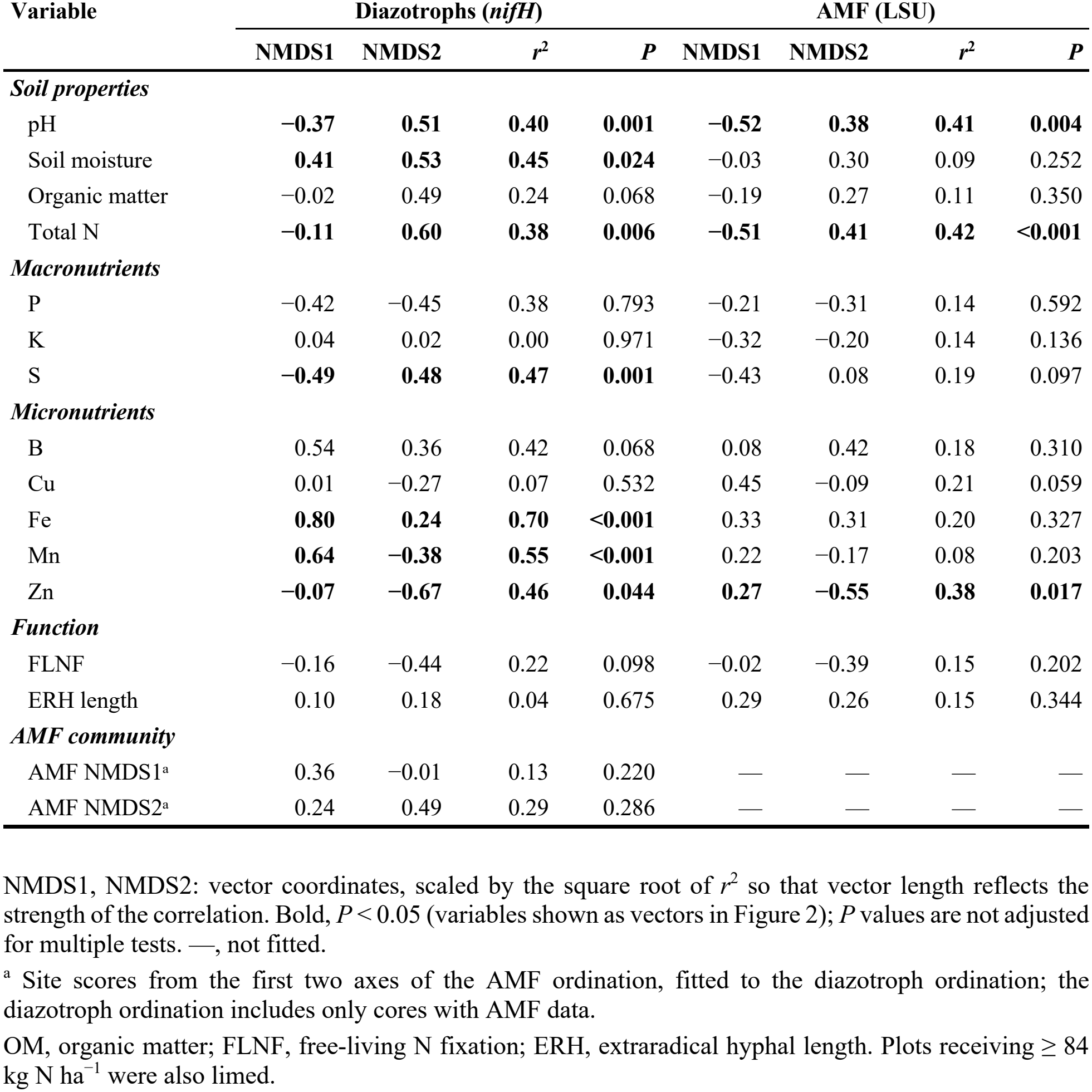
Correlations of soil and functional variables with the NMDS ordinations of diazotroph and AMF communities (Figure 2). Vectors were fitted (envfit) to plot means of site scores and variables (n = 24 plots), with significance assessed by 9,999 permutations restricted within blocks.

**Table S5:**
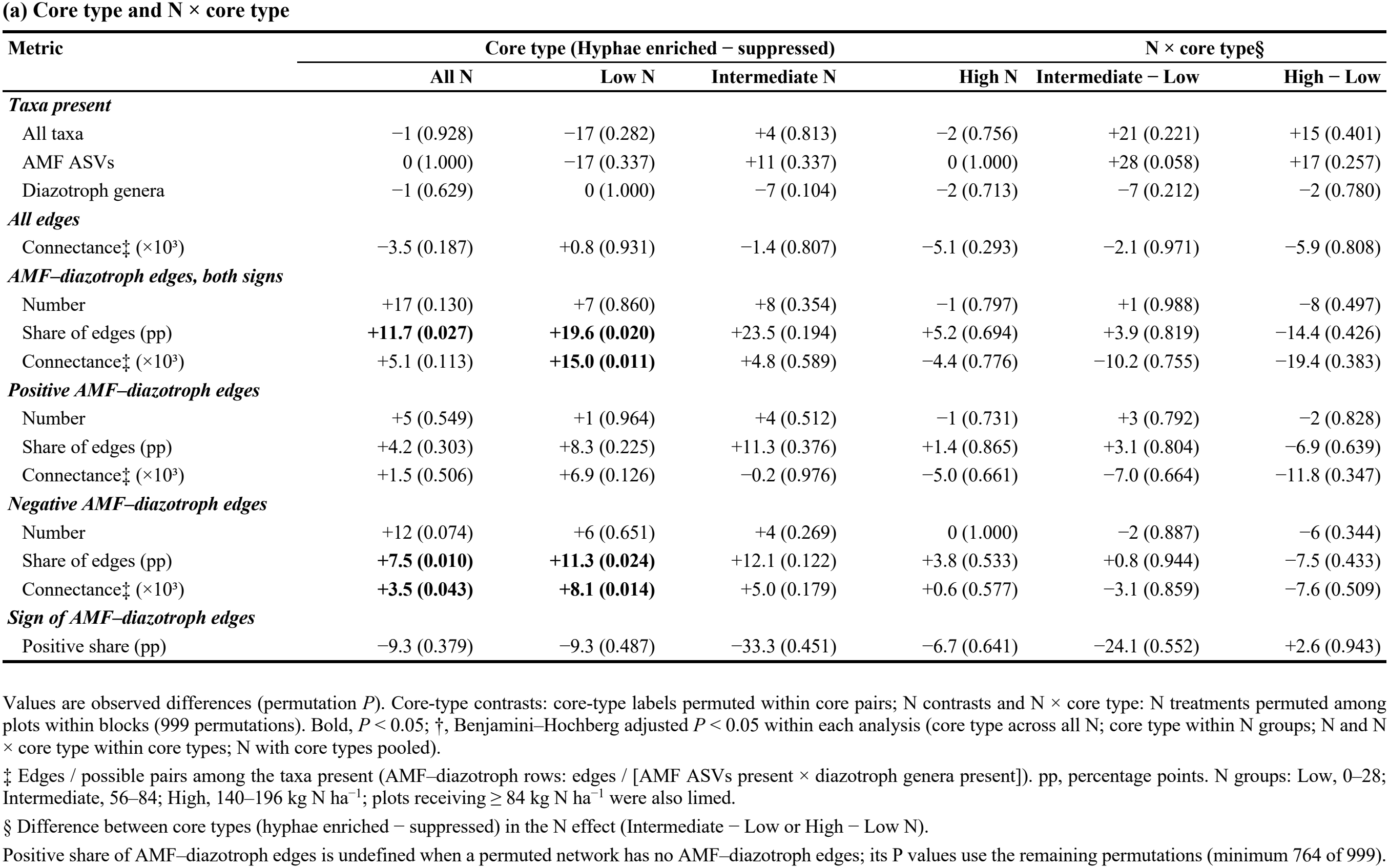
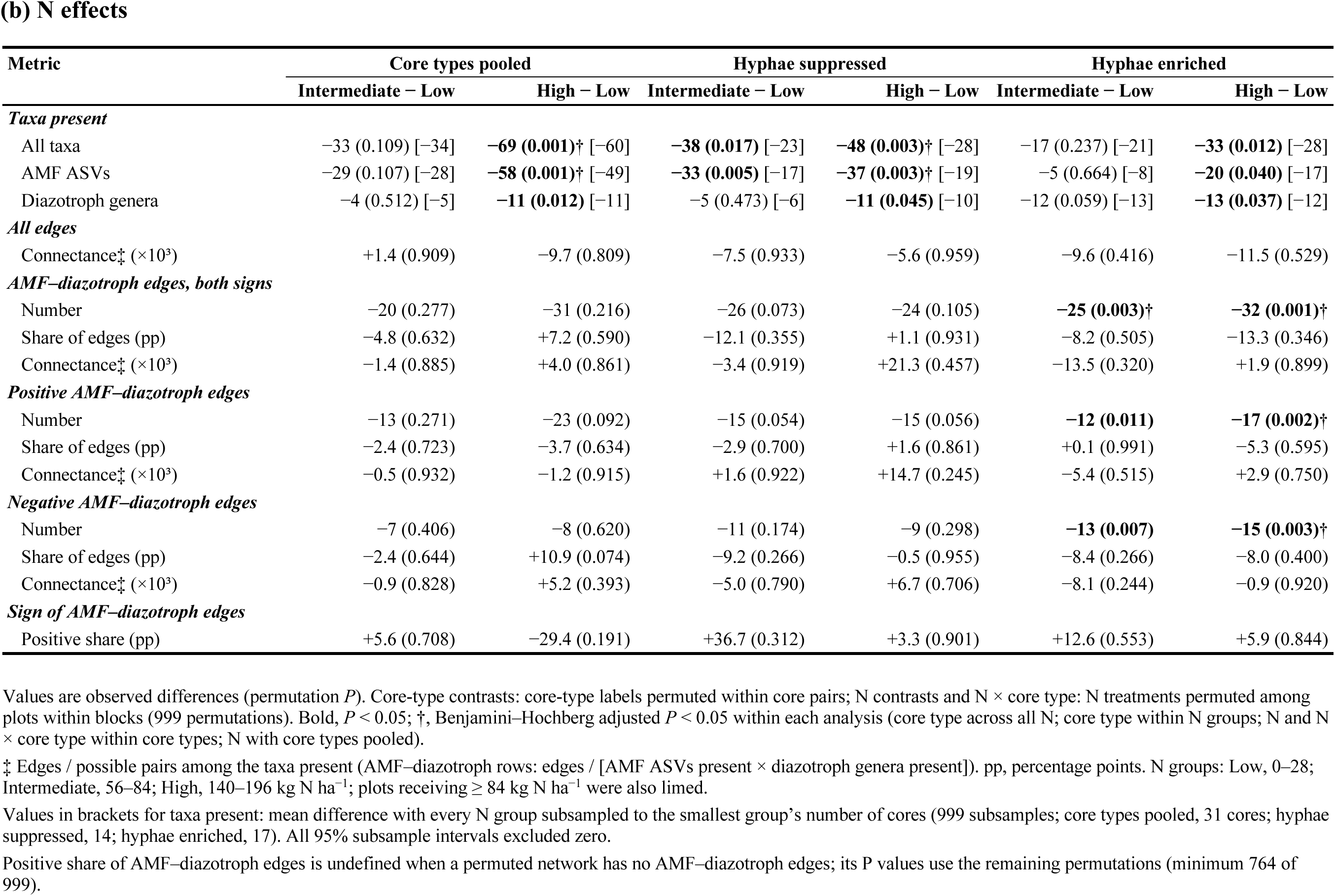
Permutation tests of AMF–diazotroph co-occurrence network metrics for all contrasts. (a) Core-type differences and N × core-type interactions; (b) N effects.

**Figure S1:**
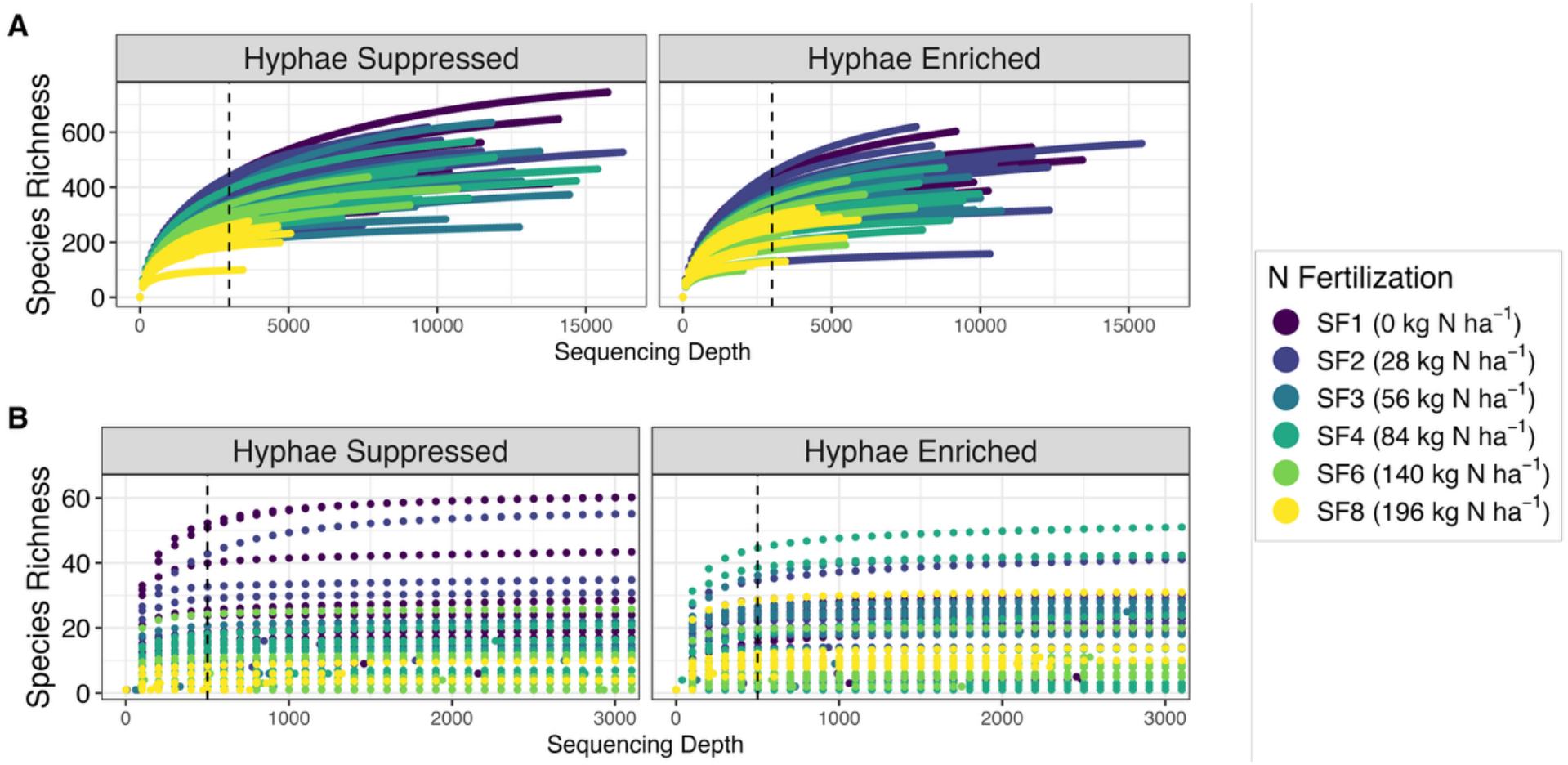
Rarefaction curves for the *nifH* library (A) and the *LSU* library (B), faceted by in-growth core (Hyphae suppressed or Hyphae enriched) and colored by N treatment. The dotted line represents the rarefaction curve cut-off for each library: 3000 reads for *nifH* (Diazotroph) and 500 reads for *LSU* (AMF).

**Figure S2:**
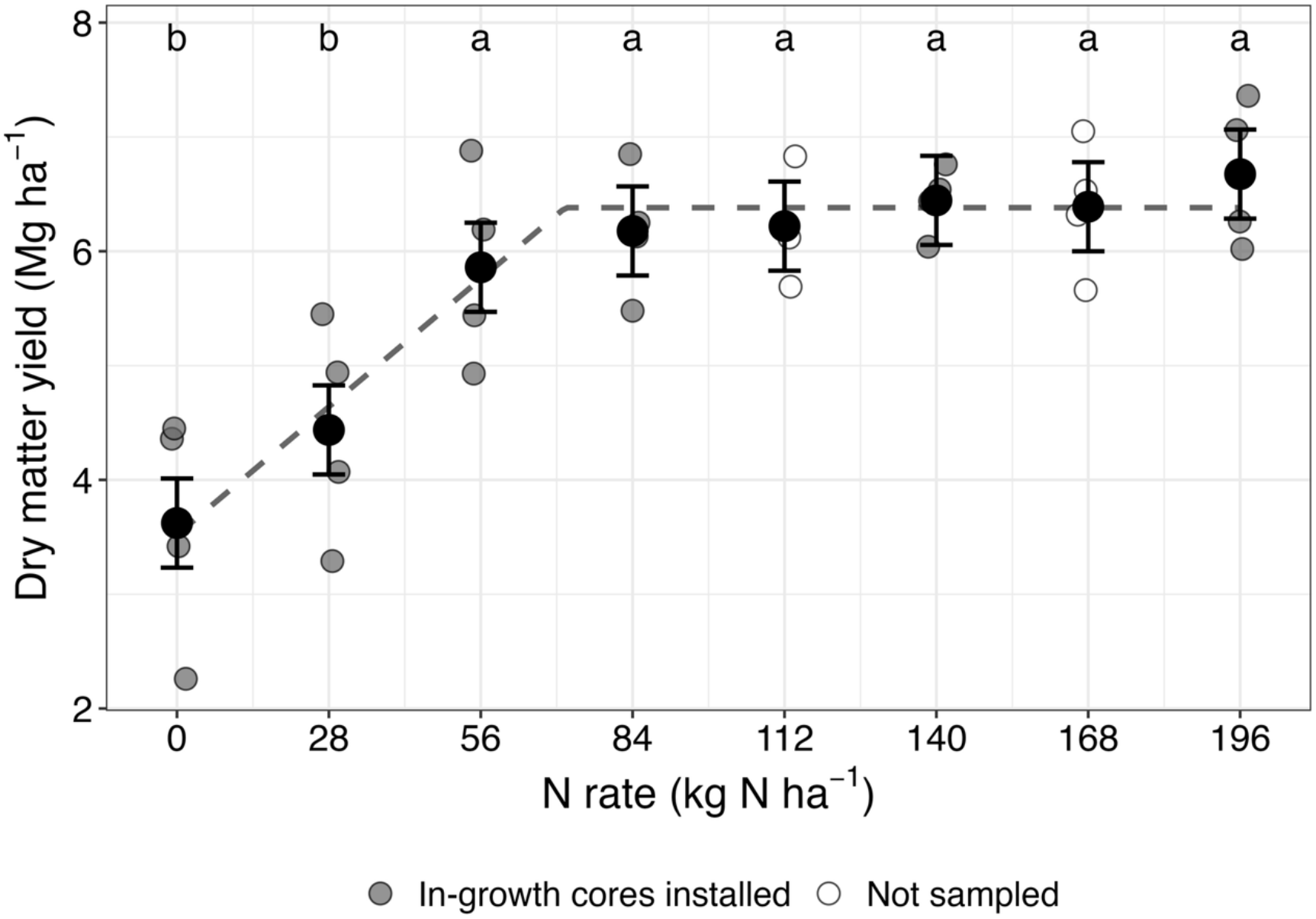
Switchgrass aboveground dry matter yield across the N fertilization gradient in 2024, the year in-growth cores were deployed. Small points are individual plots (n = 4 per N rate). Grey points are the six N rates sampled in this study; open points are the two field rates not sampled (112 and 168 kg N ha⁻¹). Black points and error bars are model-estimated means ± 95% confidence intervals for the sampled rates, from a linear model with N treatment and block. Letters mark significant differences among sampled N rates (Tukey HSD, p < 0.05). The dashed line is a linear-plateau model fitted across all eight N rates; yield reached a plateau at ∼72 kg N ha⁻¹ (∼6.4 Mg ha⁻¹). Yield data are from the KBS GLBRC data catalog.

**Figure S3:**
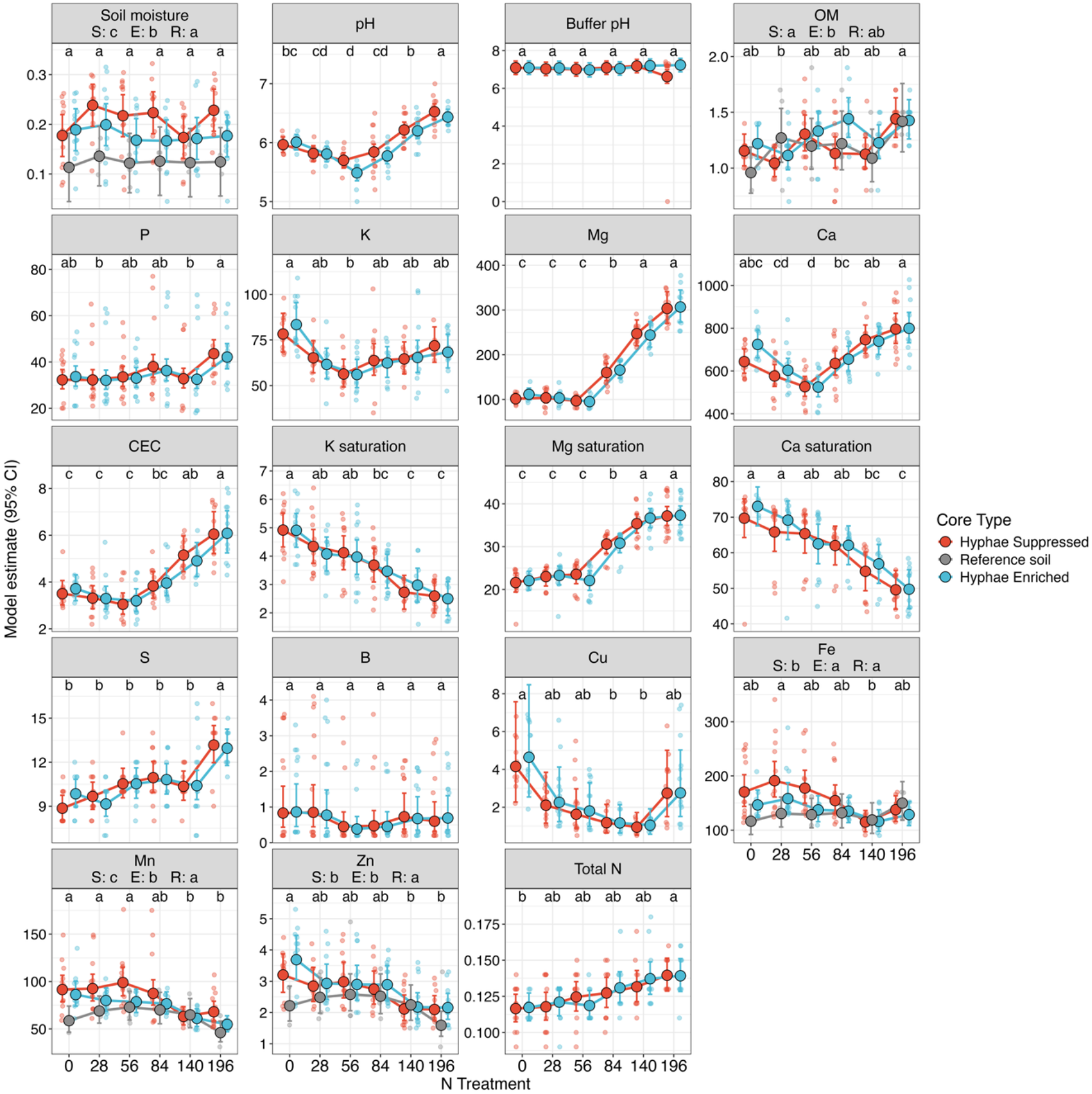
Effects of N fertilization rate and core type on soil properties, macronutrients, and micronutrients. Small points are individual cores and large points and error bars are model-estimated means with 95% confidence intervals for hyphae-suppressed and hyphae-enriched cores. When core-type was significant, comparisons were made with the adjacent field reference soil (dark gray points). Letters for significant post-hoc core-type differences are shown in the associated panel title (S: Suppressed; E: Enriched; R: Reference). Estimates are from linear mixed models with core type, N treatment, their interaction and block as fixed effects, and random intercepts for plot and core pair. Some variables were log-transformed. Letters above each panel indicate differences among N treatments, averaged over core types (Tukey-adjusted, α = 0.05).

**Figure S4:**
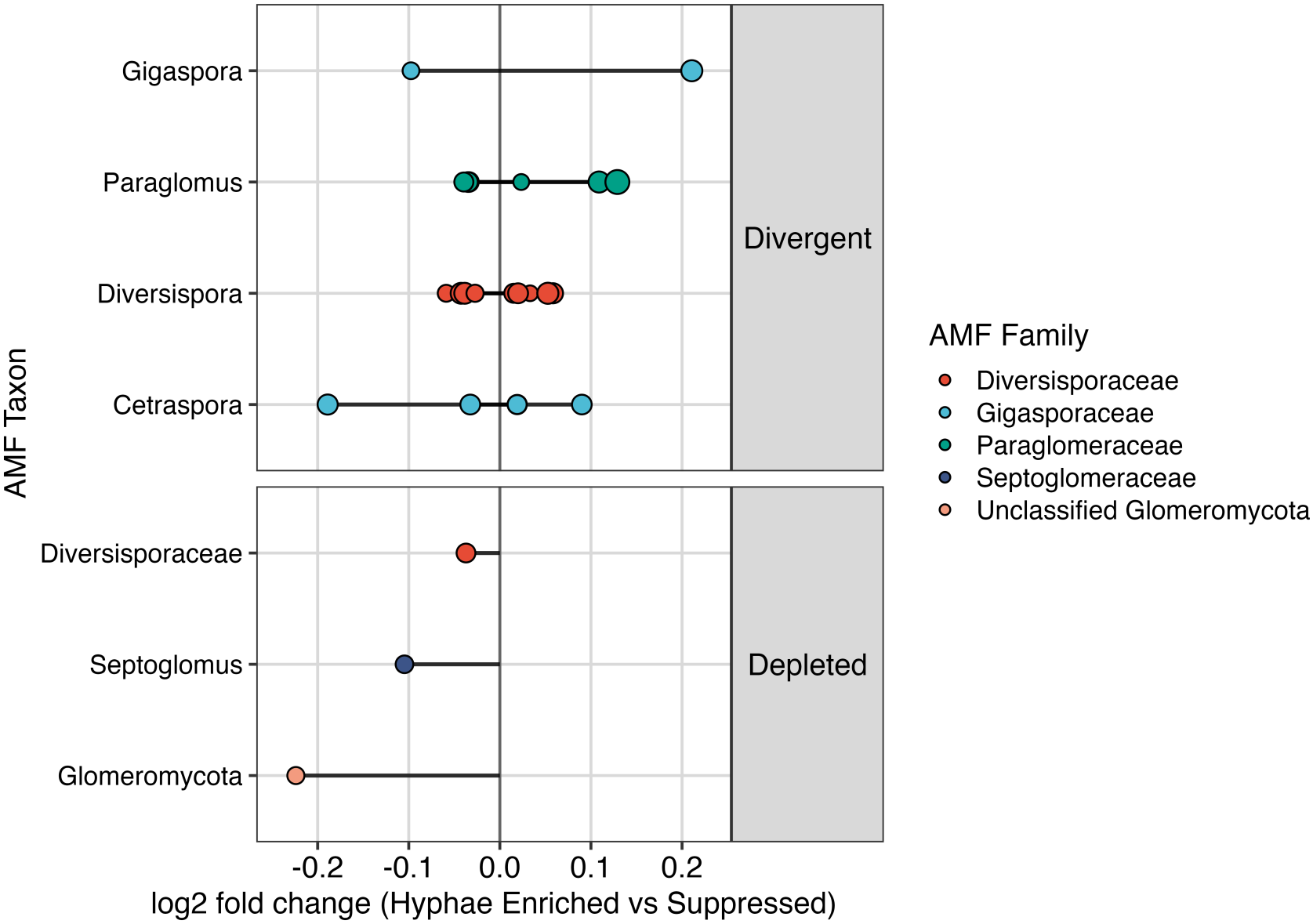
AMF taxa differentially abundant between hyphae-enriched and hyphae-suppressed cores (DESeq2, adjusted p < 0.05). Counts were summed within each plot and core type, using only complete core pairs, and modelled as ∼ plot + core type, so core types were compared within plots. Points are shrunken (apeglm) log₂ fold changes. Size is proportional to −log₁₀(adjusted p), and color indicates AMF family.

**Figure S5:**
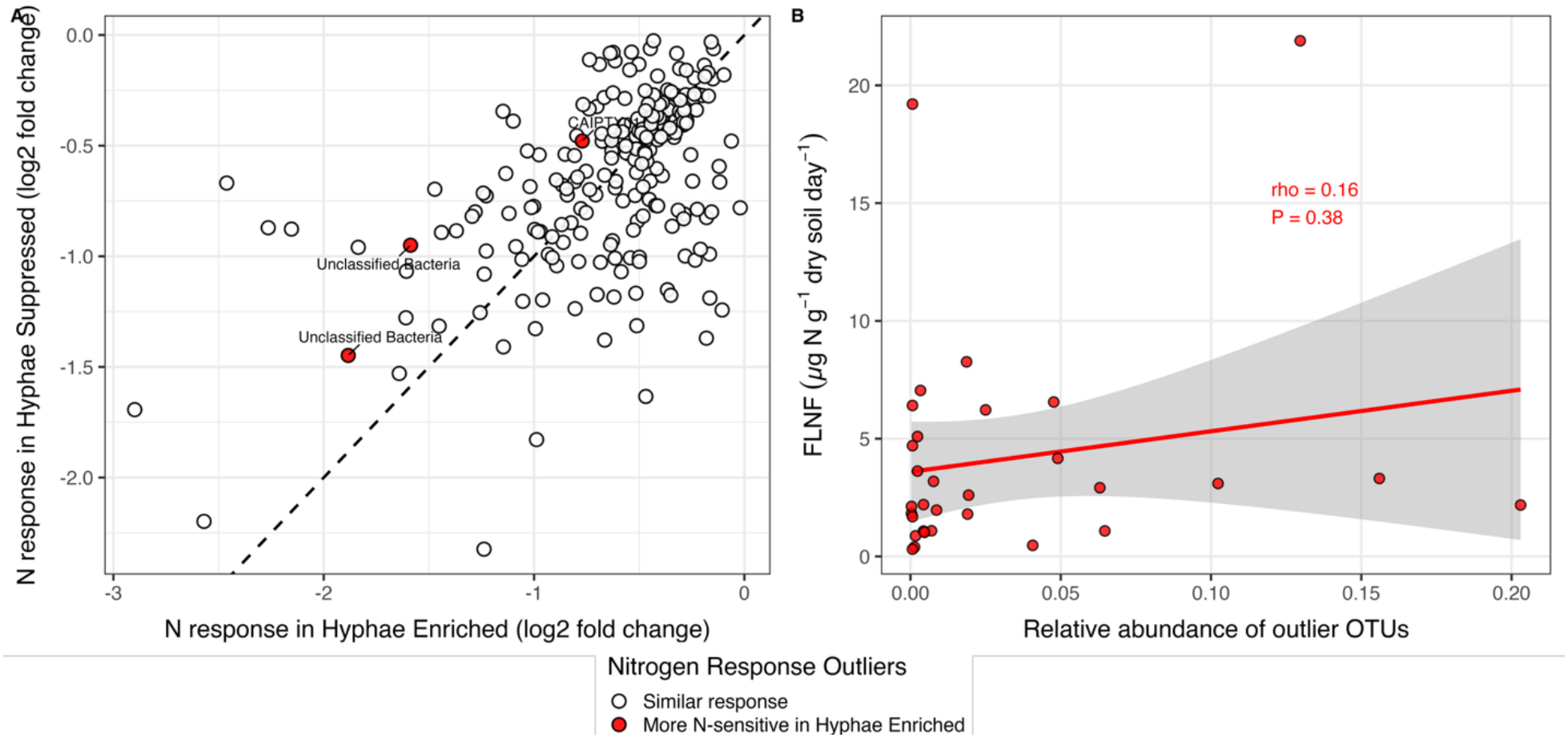
Diazotroph OTUs whose N response differed between core types, and their relationship with free-living N fixation (FLNF) **(A)** N responses of diazotroph OTUs that declined with N in both core types and were significant (adjusted p < 0.05) in at least one. Axes are DESeq2 N slopes (shrunken log₂ fold change per 20 kg N ha⁻¹) in hyphae-enriched (x) and hyphae-suppressed (y) cores. The dashed line is 1:1. Colored, labelled OTUs differed in slope between core types: a slope-difference term was tested within plots on summed counts from complete core pairs, with BH-adjusted p < 0.10 among the plotted OTUs. Red OTUs declined more steeply in hyphae-enriched cores. White OTUs had similar responses in both core types. **(B)** FLNF against the summed relative abundance (rarefied *nifH* reads) of each group of OTUs from (A), in cores where the group was detected. Lines are linear fits with 95% confidence bands, and labels give Spearman correlations (descriptive only, since cores are not independent). Statistical tests used linear mixed models of log(FLNF) with the abundance of each group, core type, N treatment, their interaction and block as fixed effects, and random intercepts for plot and core pair.

**Figure S6:**
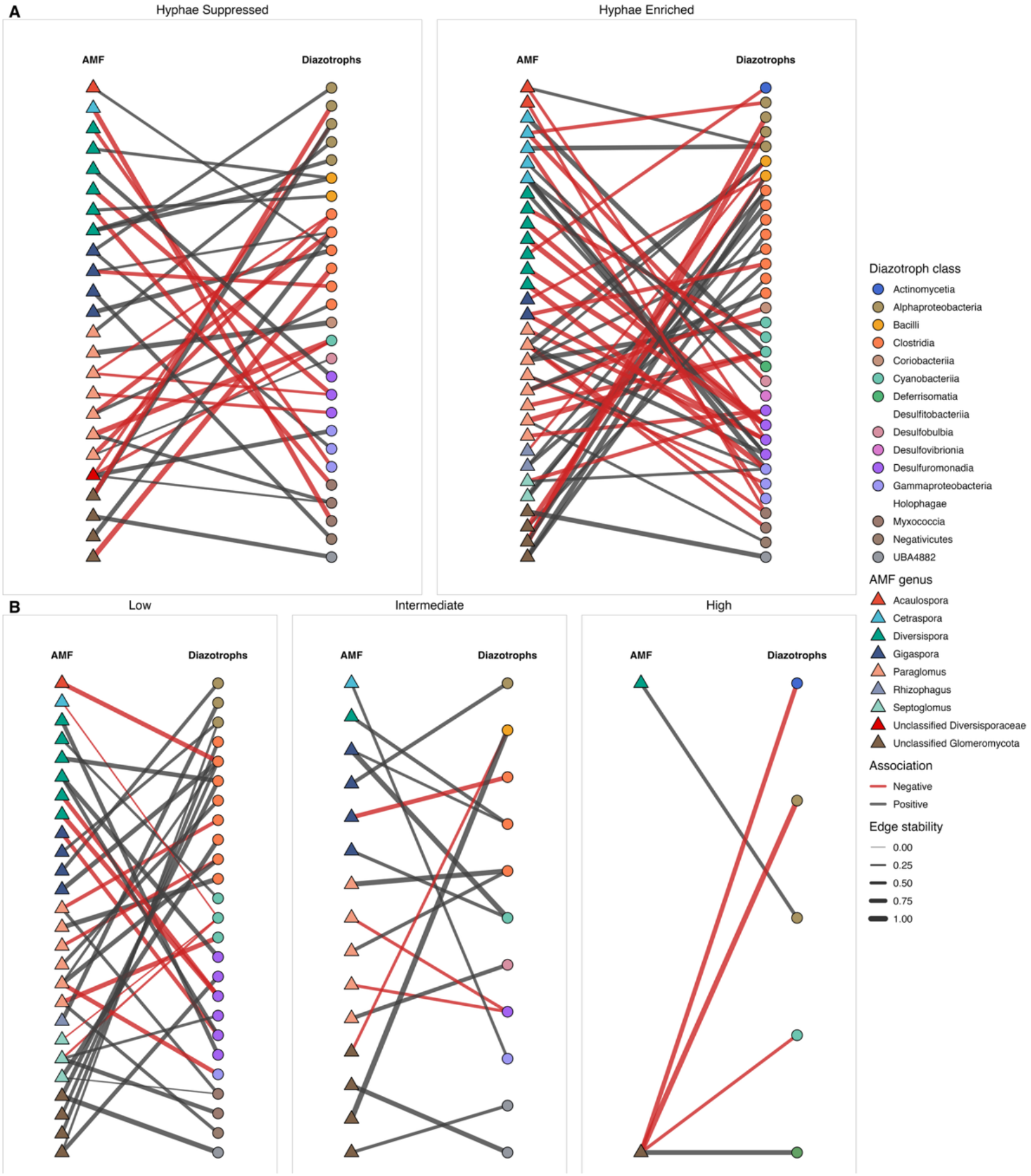
Effects of core-type (A) or N fertilization (B) on AMF–diazotroph co-occurrence networks. **(A)** AMF–diazotroph associations in networks built separately for core type or **(B)** N-fertilization at low (0-28 kg N ha^-1^), intermediate (56-84 kg N ha^-1^), or high (140 – 196 kg N ha^-1^) levels of N. Only AMF–diazotroph edges are shown. Triangles are AMF ASVs, colored by genus, and circles diazotroph genera, colored by class. Edge width indicates stability (share of StARS subsamples selecting the edge). Grey edges are positive and red edges negative associations.

**Figure S7:**
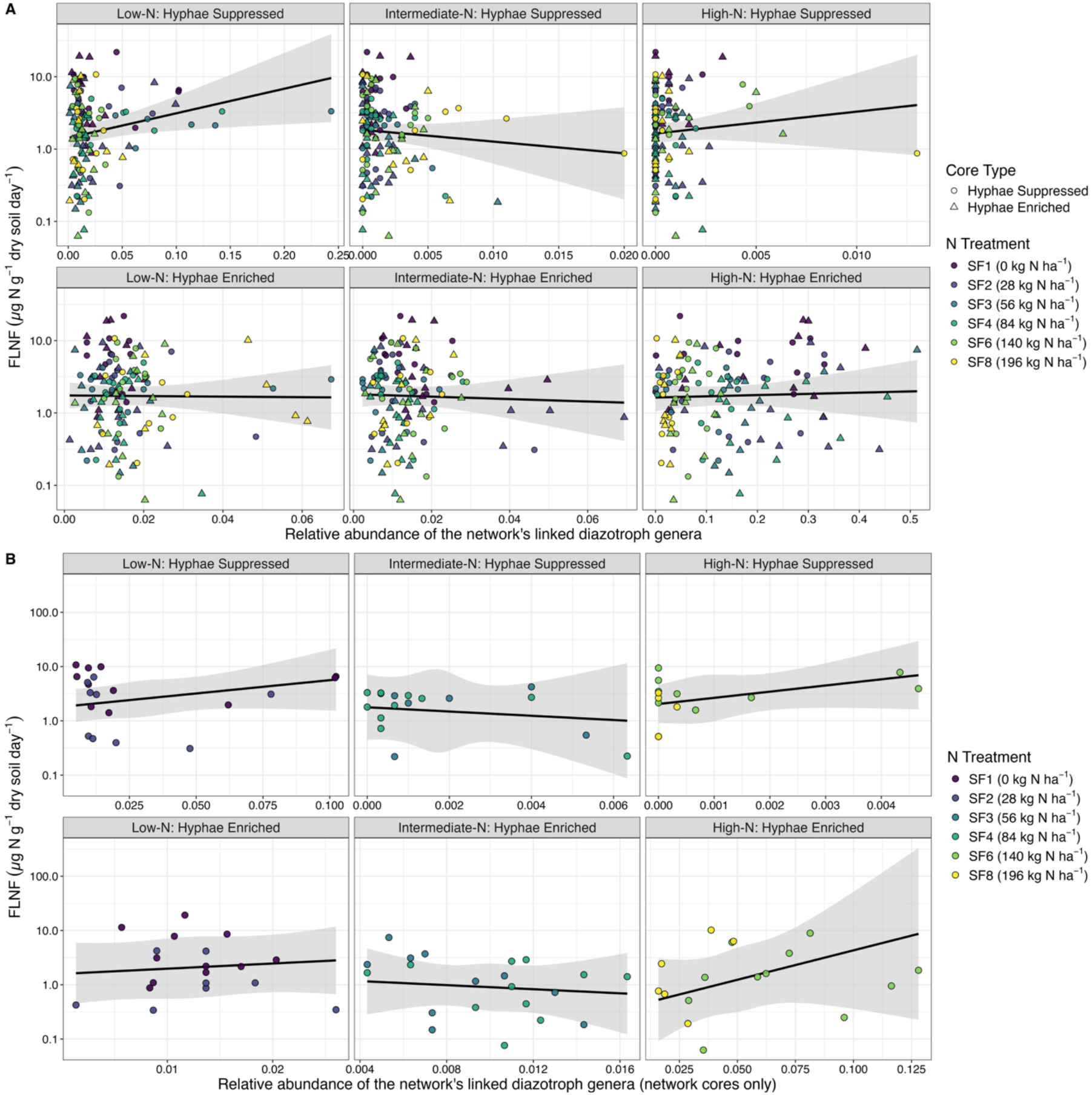
Relationship between free-living N fixation (FLNF) and the relative abundance of diazotroph genera in stable, positive AMF–diazotroph associations. Each panel shows one genus set: the diazotroph genera with at least one positive edge selected in ≥ 50% of StARS subsamples in that N group × core type network. Abundance is the summed relative abundance of all OTUs in those genera (rarefied *nifH* reads). **(A)** All cores. Points are cores, colored by N treatment, with shape indicating core type. Lines and bands are model-estimated trends with 95% confidence intervals, averaged over core type, N treatment, and block **(B)** Only the cores in each set’s own network (one core type and two N treatments). Points are colored by N treatment. Models included abundance, N treatment and block as fixed effects and a random intercept for plot. A second model that split abundance into within-plot and between-plot components gave the same conclusion. FLNF is shown on a log scale. Tests are reported in the text, with Benjamini–Hochberg correction across the six genus sets.

