## Supplemental tables and figures for "Long-term nitrogen additions and mycorrhizal hyphae jointly shape free-living diazotroph communities and their nitrogen fixation potential"

Supplemental Material

**Table S1:** Primers and PCR reaction components.

| *Amplicon* | Primers: | Reaction Components: | Thermocycler Conditions |
| --- | --- | --- | --- |
| *nifH –* stage 1 | IGK3: 5’GCIWTHTAYGGIAARGGIGGIATHGGIAA3’  DVV: 5’ATIGCRAAICCICCRCAIACIACRTC3’ | 7.5 µl Amplitaq Gold 360  1.5 µl primer forward IGK3 (10 µM, not tagged)  1.5 µl primer reverse DVV (10µM, not tagged)  3.6 µl PCR grade water  0.9 µl template DNA | 95C – 10 min  34x Cycles:   - 95C – 30 sec - 54C – 45 sec - 72C – 40 sec   72C – 7 min |
| *nifH* – stage 2 | IGK3-Linker: 5’ACACTGACGACATGGTTCTACAGCIWTHTAYGGIAARGGIGGIATHGGIAA3’  DVV-Linker: 5’TACGGTAGCAGAGACTTGGTCTATIGCRAAICCICCRCAIACIACRTC3’ | 10 µl Amplitaq Gold 360  2 µl primer forward IGK3 with linker (10 µM, tagged)  2 µl primer reverse DVV with linker (10 µM, tagged)  4.8 µl PCR grade water  1.2 µL **stage 1** DNA | 95C – 10 min  3x Cycles:   - 95C – 30 sec - 56C – 45 sec - 72C – 40 sec   72C – 7 min |
| *LSU* | LROR-Linker: 5’ACACTGACGACATGGTTCTACA ACCCGCTGAACTTAAGC3’  FLR2-Linker: 5’TACGGTAGCAGAGACTTGGTCT TCGTTTAAAGCCATTACGTC3’ | 2.5 µl QuantaBio Accustart Buffer  2.5 µl 200 µM dNTPs  1.25 µl 50 mM MgCl_2_  1.5 µl LROR with linker (10 µM, tagged)  1.5 uL FLR2 with linker (10 µM, tagged)  0.15 µl QuantaBio Taq  0.125 µl 20 mg/mL BSA  14.475 µl PCR grade water  1 µl template DNA | 94C – 5 min  10x Cycles:   - 95C – 30 sec - 58-48C – 30sec - 72C – 1.5 min   20x Cycles:   - 95C – 30 sec - 48C – 30 sec - 72C – 1.5 min   72C – 10 min |

**Table S2:** Effects of N treatment, core type and their interaction on soil properties in hyphae-suppressed and hyphae-enriched in-growth cores. Kenward–Roger Type II F tests from linear mixed models with N treatment, core type, their interaction and block as fixed effects, and random intercepts for plot and core pair.

| **Variable** | **N** | | | **Core type** | | | **N × Core type** | | |
| --- | --- | --- | --- | --- | --- | --- | --- | --- | --- |
|  | ***F*** | ***P*** | ***P_adj_*** | ***F*** | ***P*** | ***P_adj_*** | ***F*** | ***P*** | ***P_adj_*** |
| ***Soil properties*** | | | | | | | | | |
| Soil moisture | 0.89 | 0.512 | 0.540 | 9.92 | 0.002 | **0.012** | 1.43 | 0.226 | 0.613 |
| pH | 33.17 | <0.001 | **<0.001** | 4.36 | 0.041 | 0.111 | 1.65 | 0.160 | 0.507 |
| Buffer pH | 0.51 | 0.768 | 0.768 | 0.98 | 0.326 | 0.563 | 1.01 | 0.421 | 0.799 |
| Organic matter^a^ | 3.71 | 0.022 | **0.028** | 10.22 | 0.002 | **0.012** | 2.28 | 0.057 | 0.507 |
| Total N^a^ | 4.19 | 0.014 | **0.022** | 0.29 | 0.591 | 0.701 | 0.61 | 0.695 | 0.853 |
| Cation exchange capacity^a^ | 15.43 | <0.001 | **<0.001** | 0.48 | 0.493 | 0.631 | 0.57 | 0.725 | 0.853 |
| ***Macronutrients*** | | | | | | | | | |
| P^a^ | 3.59 | 0.025 | **0.029** | 0.64 | 0.428 | 0.631 | 0.81 | 0.547 | 0.799 |
| K^a^ | 4.54 | 0.010 | **0.018** | 0.13 | 0.717 | 0.778 | 0.47 | 0.794 | 0.853 |
| Mg^a^ | 85.21 | <0.001 | **<0.001** | 1.95 | 0.168 | 0.354 | 1.79 | 0.128 | 0.507 |
| Ca^a^ | 15.27 | <0.001 | **<0.001** | 4.66 | 0.034 | 0.109 | 1.79 | 0.128 | 0.507 |
| S^a^ | 9.95 | <0.001 | **<0.001** | 0.04 | 0.845 | 0.845 | 1.05 | 0.397 | 0.799 |
| ***Base saturation*** | | | | | | | | | |
| K saturation | 12.09 | <0.001 | **<0.001** | 0.50 | 0.481 | 0.631 | 0.46 | 0.808 | 0.853 |
| Mg saturation | 59.23 | <0.001 | **<0.001** | 0.11 | 0.737 | 0.778 | 0.57 | 0.721 | 0.853 |
| Ca saturation | 11.55 | <0.001 | **<0.001** | 1.02 | 0.316 | 0.563 | 0.87 | 0.506 | 0.799 |
| ***Micronutrients*** | | | | | | | | | |
| B^a^ | 0.95 | 0.480 | 0.536 | 0.46 | 0.498 | 0.631 | 0.92 | 0.472 | 0.799 |
| Cu^a^ | 3.89 | 0.018 | **0.027** | 2.69 | 0.106 | 0.251 | 0.33 | 0.895 | 0.895 |
| Fe^a^ | 3.80 | 0.020 | **0.027** | 20.71 | <0.001 | **<0.001** | 1.72 | 0.143 | 0.507 |
| Mn^a^ | 7.54 | 0.001 | **0.002** | 19.95 | <0.001 | **<0.001** | 1.16 | 0.337 | 0.799 |
| Zn^a^ | 4.67 | 0.009 | **0.017** | 6.70 | 0.012 | **0.045** | 2.01 | 0.089 | 0.507 |

*P_adj_*, Benjamini–Hochberg adjusted *P* across the 19 soil variables within each term; bold, *P_adj_* < 0.05.

^a^ Log-transformed before analysis.

Degrees of freedom (numerator, denominator): N, 5 and 14.97–15.00; core type, 1 and 65.45–65.71; N × core type, 5 and 65.45–65.71. Denominator df are Kenward–Roger approximations.

Plots receiving ≥ 84 kg N ha^−1^ were also limed.

**Table S3**: Soil properties of fertilized plots relative to the unfertilized control, for all fertilized plots and separately for unlimed (28–56 kg N ha^−1^) and limed (84–196 kg N ha^−1^) fertilized plots.

|  |  | **Fertilized plots vs. unfertilized control** | | |
| --- | --- | --- | --- | --- |
| **Soil property** | **Effect scale** | **All (28–196)** | **Unlimed (28–56)** | **Limed (84–196)** |
| *General properties* | | | | |
| Soil moisture | g g^−1^ | +0.013 ± 0.018 | +0.022 ± 0.021 | +0.007 ± 0.019 |
| pH | pH units | −0.01 ± 0.06 | **−0.28 ± 0.07**** | **+0.18 ± 0.06*** |
| Buffer pH | pH units | −0.04 ± 0.14 | −0.07 ± 0.15 | −0.03 ± 0.14 |
| Organic matter | % | +5.5 ± 6.0 | +0.5 ± 6.4 | +8.9 ± 6.5 |
| CEC | % | +14.8 ± 8.3 | −11.0 ± 7.2 | **+36.2 ± 10.3**** |
| *Macronutrients* | | | | |
| Total N | % | **+10.0 ± 4.1*** | +3.1 ± 4.3 | **+14.8 ± 4.5**** |
| P | % | +7.4 ± 6.9 | −0.7 ± 7.2 | +13.3 ± 7.7 |
| K | % | **−21.6 ± 4.9**** | **−26.2 ± 5.2**** | **−18.4 ± 5.4*** |
| Ca | % | −4.4 ± 4.1 | **−18.5 ± 3.9**** | +6.3 ± 4.8 |
| Mg | % | **+54.6 ± 9.0***** | −6.4 ± 6.1 | **+116.5 ± 13.3***** |
| S | % | **+15.5 ± 4.9*** | +6.6 ± 5.1 | **+22.0 ± 5.5**** |
| *Base saturation* | | | | |
| K saturation | pp | **−1.5 ± 0.3***** | −0.8 ± 0.3 | **−1.9 ± 0.3***** |
| Ca saturation | pp | **−11.6 ± 2.5**** | −5.7 ± 2.9 | **−15.5 ± 2.7***** |
| Mg saturation | pp | **+8.1 ± 1.0***** | +1.1 ± 1.1 | **+12.8 ± 1.0***** |
| *Micronutrients* | | | | |
| B | % | −30.5 ± 22.9 | −31.3 ± 25.2 | −29.8 ± 24.3 |
| Cu | % | **−62.5 ± 11.5*** | −55.9 ± 15.1 | **−66.4 ± 10.8**** |
| Fe | % | −9.4 ± 7.4 | +4.2 ± 9.5 | −17.5 ± 7.1 |
| Mn | % | −15.7 ± 5.9 | −2.0 ± 7.7 | **−23.8 ± 5.6**** |
| Zn | % | **−25.7 ± 7.2*** | −15.3 ± 9.1 | **−31.8 ± 6.9**** |

Values are model-estimated effects ± SE from planned contrasts in linear mixed models (N treatment × core type + block, with random plot and core-pair effects), averaged over core types. Positive values indicate higher values in fertilized plots than in the unfertilized control.

Effect scale: %, percent change relative to the control, back-transformed from models fitted to log-transformed data (SE by the delta method); CEC, cation exchange capacity; g g^−1^, pH units and pp (percentage points), differences (fertilized − control) from models fitted to untransformed data.

Contrasts were tested with Kenward–Roger *F* tests (1 and ~15 df), and *P* values were Benjamini–Hochberg adjusted across the 19 soil properties within each contrast: * *P* < 0.05, ** *P* < 0.01, *** *P* < 0.001. Significant effects are shown in bold.

Plots receiving ≥ 84 kg N ha^−1^ yr^−1^ were limed in 2018. N rates are in kg N ha^−1^ yr^−1^.

**Table S4:** Correlations of soil and functional variables with the NMDS ordinations of diazotroph and AMF communities (Figure 2). Vectors were fitted (envfit) to plot means of site scores and variables (n = 24 plots), with significance assessed by 9,999 permutations restricted within blocks.

| **Variable** | **Diazotrophs (*nifH*)** | | | | **AMF (LSU)** | | | |
| --- | --- | --- | --- | --- | --- | --- | --- | --- |
|  | **NMDS1** | **NMDS2** | ***r*^2^** | ***P*** | **NMDS1** | **NMDS2** | ***r*^2^** | ***P*** |
| ***Soil properties*** | | | | | | | | |
| pH | **−0.37** | **0.51** | **0.40** | **0.001** | **−0.52** | **0.38** | **0.41** | **0.004** |
| Soil moisture | **0.41** | **0.53** | **0.45** | **0.024** | −0.03 | 0.30 | 0.09 | 0.252 |
| Organic matter | −0.02 | 0.49 | 0.24 | 0.068 | −0.19 | 0.27 | 0.11 | 0.350 |
| Total N | **−0.11** | **0.60** | **0.38** | **0.006** | **−0.51** | **0.41** | **0.42** | **<0.001** |
| ***Macronutrients*** | | | | | | | | |
| P | −0.42 | −0.45 | 0.38 | 0.793 | −0.21 | −0.31 | 0.14 | 0.592 |
| K | 0.04 | 0.02 | 0.00 | 0.971 | −0.32 | −0.20 | 0.14 | 0.136 |
| S | **−0.49** | **0.48** | **0.47** | **0.001** | −0.43 | 0.08 | 0.19 | 0.097 |
| ***Micronutrients*** | | | | | | | | |
| B | 0.54 | 0.36 | 0.42 | 0.068 | 0.08 | 0.42 | 0.18 | 0.310 |
| Cu | 0.01 | −0.27 | 0.07 | 0.532 | 0.45 | −0.09 | 0.21 | 0.059 |
| Fe | **0.80** | **0.24** | **0.70** | **<0.001** | 0.33 | 0.31 | 0.20 | 0.327 |
| Mn | **0.64** | **−0.38** | **0.55** | **<0.001** | 0.22 | −0.17 | 0.08 | 0.203 |
| Zn | **−0.07** | **−0.67** | **0.46** | **0.044** | **0.27** | **−0.55** | **0.38** | **0.017** |
| ***Function*** | | | | | | | | |
| FLNF | −0.16 | −0.44 | 0.22 | 0.098 | −0.02 | −0.39 | 0.15 | 0.202 |
| ERH length | 0.10 | 0.18 | 0.04 | 0.675 | 0.29 | 0.26 | 0.15 | 0.344 |
| ***AMF community*** | | | | | | | | |
| AMF NMDS1ᵃ | 0.36 | −0.01 | 0.13 | 0.220 | — | — | — | — |
| AMF NMDS2ᵃ | 0.24 | 0.49 | 0.29 | 0.286 | — | — | — | — |

NMDS1, NMDS2: vector coordinates, scaled by the square root of *r*^2^ so that vector length reflects the strength of the correlation. Bold, *P* < 0.05 (variables shown as vectors in Figure 2); *P* values are not adjusted for multiple tests. —, not fitted.

^a^ Site scores from the first two axes of the AMF ordination, fitted to the diazotroph ordination; the diazotroph ordination includes only cores with AMF data.

OM, organic matter; FLNF, free-living N fixation; ERH, extraradical hyphal length. Plots receiving ≥ 84 kg N ha^−1^ were also limed.

**Table S5:** Permutation tests of AMF–diazotroph co-occurrence network metrics for all contrasts. (a) Core-type differences and N × core-type interactions; (b) N effects.

**(a) Core type and N × core type**

| **Metric** | **Core type (Hyphae enriched − suppressed)** | | | | **N × core type§** | |
| --- | --- | --- | --- | --- | --- | --- |
|  | **All N** | **Low N** | **Intermediate N** | **High N** | **Intermediate − Low** | **High − Low** |
| ***Taxa present*** | | | | | | |
| All taxa | −1 (0.928) | −17 (0.282) | +4 (0.813) | −2 (0.756) | +21 (0.221) | +15 (0.401) |
| AMF ASVs | 0 (1.000) | −17 (0.337) | +11 (0.337) | 0 (1.000) | +28 (0.058) | +17 (0.257) |
| Diazotroph genera | −1 (0.629) | 0 (1.000) | −7 (0.104) | −2 (0.713) | −7 (0.212) | −2 (0.780) |
| ***All edges*** | | | | | | |
| Connectance‡ (×10³) | −3.5 (0.187) | +0.8 (0.931) | −1.4 (0.807) | −5.1 (0.293) | −2.1 (0.971) | −5.9 (0.808) |
| ***AMF–diazotroph edges, both signs*** | | | | | | |
| Number | +17 (0.130) | +7 (0.860) | +8 (0.354) | −1 (0.797) | +1 (0.988) | −8 (0.497) |
| Share of edges (pp) | **+11.7 (0.027)** | **+19.6 (0.020)** | +23.5 (0.194) | +5.2 (0.694) | +3.9 (0.819) | −14.4 (0.426) |
| Connectance‡ (×10³) | +5.1 (0.113) | **+15.0 (0.011)** | +4.8 (0.589) | −4.4 (0.776) | −10.2 (0.755) | −19.4 (0.383) |
| ***Positive AMF–diazotroph edges*** | | | | | | |
| Number | +5 (0.549) | +1 (0.964) | +4 (0.512) | −1 (0.731) | +3 (0.792) | −2 (0.828) |
| Share of edges (pp) | +4.2 (0.303) | +8.3 (0.225) | +11.3 (0.376) | +1.4 (0.865) | +3.1 (0.804) | −6.9 (0.639) |
| Connectance‡ (×10³) | +1.5 (0.506) | +6.9 (0.126) | −0.2 (0.976) | −5.0 (0.661) | −7.0 (0.664) | −11.8 (0.347) |
| ***Negative AMF–diazotroph edges*** | | | | | | |
| Number | +12 (0.074) | +6 (0.651) | +4 (0.269) | 0 (1.000) | −2 (0.887) | −6 (0.344) |
| Share of edges (pp) | **+7.5 (0.010)** | **+11.3 (0.024)** | +12.1 (0.122) | +3.8 (0.533) | +0.8 (0.944) | −7.5 (0.433) |
| Connectance‡ (×10³) | **+3.5 (0.043)** | **+8.1 (0.014)** | +5.0 (0.179) | +0.6 (0.577) | −3.1 (0.859) | −7.6 (0.509) |
| ***Sign of AMF–diazotroph edges*** | | | | | | |
| Positive share (pp) | −9.3 (0.379) | −9.3 (0.487) | −33.3 (0.451) | −6.7 (0.641) | −24.1 (0.552) | +2.6 (0.943) |

Values are observed differences (permutation *P*). Core-type contrasts: core-type labels permuted within core pairs; N contrasts and N × core type: N treatments permuted among plots within blocks (999 permutations). Bold, *P* < 0.05; †, Benjamini–Hochberg adjusted *P* < 0.05 within each analysis (core type across all N; core type within N groups; N and N × core type within core types; N with core types pooled).

‡ Edges / possible pairs among the taxa present (AMF–diazotroph rows: edges / [AMF ASVs present × diazotroph genera present]). pp, percentage points. N groups: Low, 0–28; Intermediate, 56–84; High, 140–196 kg N ha^−1^; plots receiving ≥ 84 kg N ha^−1^ were also limed.

§ Difference between core types (hyphae enriched − suppressed) in the N effect (Intermediate − Low or High − Low N).

Positive share of AMF–diazotroph edges is undefined when a permuted network has no AMF–diazotroph edges; its P values use the remaining permutations (minimum 764 of 999).

**Table S5 (continued): (b) N effects**

| **Metric** | **Core types pooled** | | **Hyphae suppressed** | | **Hyphae enriched** | |
| --- | --- | --- | --- | --- | --- | --- |
|  | **Intermediate − Low** | **High − Low** | **Intermediate − Low** | **High − Low** | **Intermediate − Low** | **High − Low** |
| ***Taxa present*** | | | | | | |
| All taxa | −33 (0.109) [−34] | **−69 (0.001)†** [−60] | **−38 (0.017)** [−23] | **−48 (0.003)†** [−28] | −17 (0.237) [−21] | **−33 (0.012)** [−28] |
| AMF ASVs | −29 (0.107) [−28] | **−58 (0.001)†** [−49] | **−33 (0.005)** [−17] | **−37 (0.003)†** [−19] | −5 (0.664) [−8] | **−20 (0.040)** [−17] |
| Diazotroph genera | −4 (0.512) [−5] | **−11 (0.012)** [−11] | −5 (0.473) [−6] | **−11 (0.045)** [−10] | −12 (0.059) [−13] | **−13 (0.037)** [−12] |
| ***All edges*** | | | | | | |
| Connectance‡ (×10³) | +1.4 (0.909) | −9.7 (0.809) | −7.5 (0.933) | −5.6 (0.959) | −9.6 (0.416) | −11.5 (0.529) |
| ***AMF–diazotroph edges, both signs*** | | | | | | |
| Number | −20 (0.277) | −31 (0.216) | −26 (0.073) | −24 (0.105) | **−25 (0.003)†** | **−32 (0.001)†** |
| Share of edges (pp) | −4.8 (0.632) | +7.2 (0.590) | −12.1 (0.355) | +1.1 (0.931) | −8.2 (0.505) | −13.3 (0.346) |
| Connectance‡ (×10³) | −1.4 (0.885) | +4.0 (0.861) | −3.4 (0.919) | +21.3 (0.457) | −13.5 (0.320) | +1.9 (0.899) |
| ***Positive AMF–diazotroph edges*** | | | | | | |
| Number | −13 (0.271) | −23 (0.092) | −15 (0.054) | −15 (0.056) | **−12 (0.011)** | **−17 (0.002)†** |
| Share of edges (pp) | −2.4 (0.723) | −3.7 (0.634) | −2.9 (0.700) | +1.6 (0.861) | +0.1 (0.991) | −5.3 (0.595) |
| Connectance‡ (×10³) | −0.5 (0.932) | −1.2 (0.915) | +1.6 (0.922) | +14.7 (0.245) | −5.4 (0.515) | +2.9 (0.750) |
| ***Negative AMF–diazotroph edges*** | | | | | | |
| Number | −7 (0.406) | −8 (0.620) | −11 (0.174) | −9 (0.298) | **−13 (0.007)** | **−15 (0.003)†** |
| Share of edges (pp) | −2.4 (0.644) | +10.9 (0.074) | −9.2 (0.266) | −0.5 (0.955) | −8.4 (0.266) | −8.0 (0.400) |
| Connectance‡ (×10³) | −0.9 (0.828) | +5.2 (0.393) | −5.0 (0.790) | +6.7 (0.706) | −8.1 (0.244) | −0.9 (0.920) |
| ***Sign of AMF–diazotroph edges*** | | | | | | |
| Positive share (pp) | +5.6 (0.708) | −29.4 (0.191) | +36.7 (0.312) | +3.3 (0.901) | +12.6 (0.553) | +5.9 (0.844) |

Values are observed differences (permutation *P*). Core-type contrasts: core-type labels permuted within core pairs; N contrasts and N × core type: N treatments permuted among plots within blocks (999 permutations). Bold, *P* < 0.05; †, Benjamini–Hochberg adjusted *P* < 0.05 within each analysis (core type across all N; core type within N groups; N and N × core type within core types; N with core types pooled).

‡ Edges / possible pairs among the taxa present (AMF–diazotroph rows: edges / [AMF ASVs present × diazotroph genera present]). pp, percentage points. N groups: Low, 0–28; Intermediate, 56–84; High, 140–196 kg N ha^−1^; plots receiving ≥ 84 kg N ha^−1^ were also limed.

Values in brackets for taxa present: mean difference with every N group subsampled to the smallest group’s number of cores (999 subsamples; core types pooled, 31 cores; hyphae suppressed, 14; hyphae enriched, 17). All 95% subsample intervals excluded zero.

Positive share of AMF–diazotroph edges is undefined when a permuted network has no AMF–diazotroph edges; its P values use the remaining permutations (minimum 764 of 999).

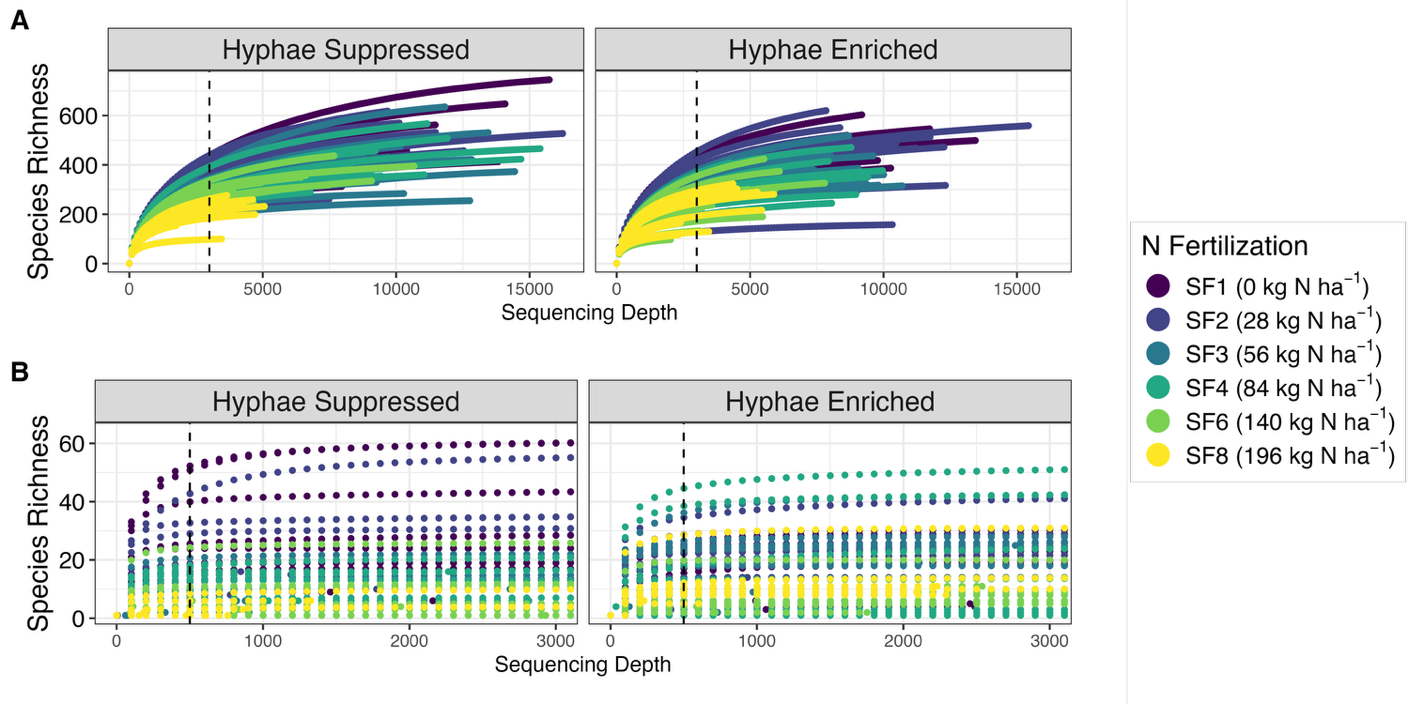
**Figure S1:**

**Figure S1:** Rarefaction curves for the nifH library (A) and the LSU library (B), faceted by in-growth core (Hyphae suppressed or Hyphae enriched) and colored by N treatment. The dotted line represents the rarefaction curve cut-off for each library: 3000 reads for nifH (Diazotroph) and 500 reads for LSU (AMF).

**Figure S2:**

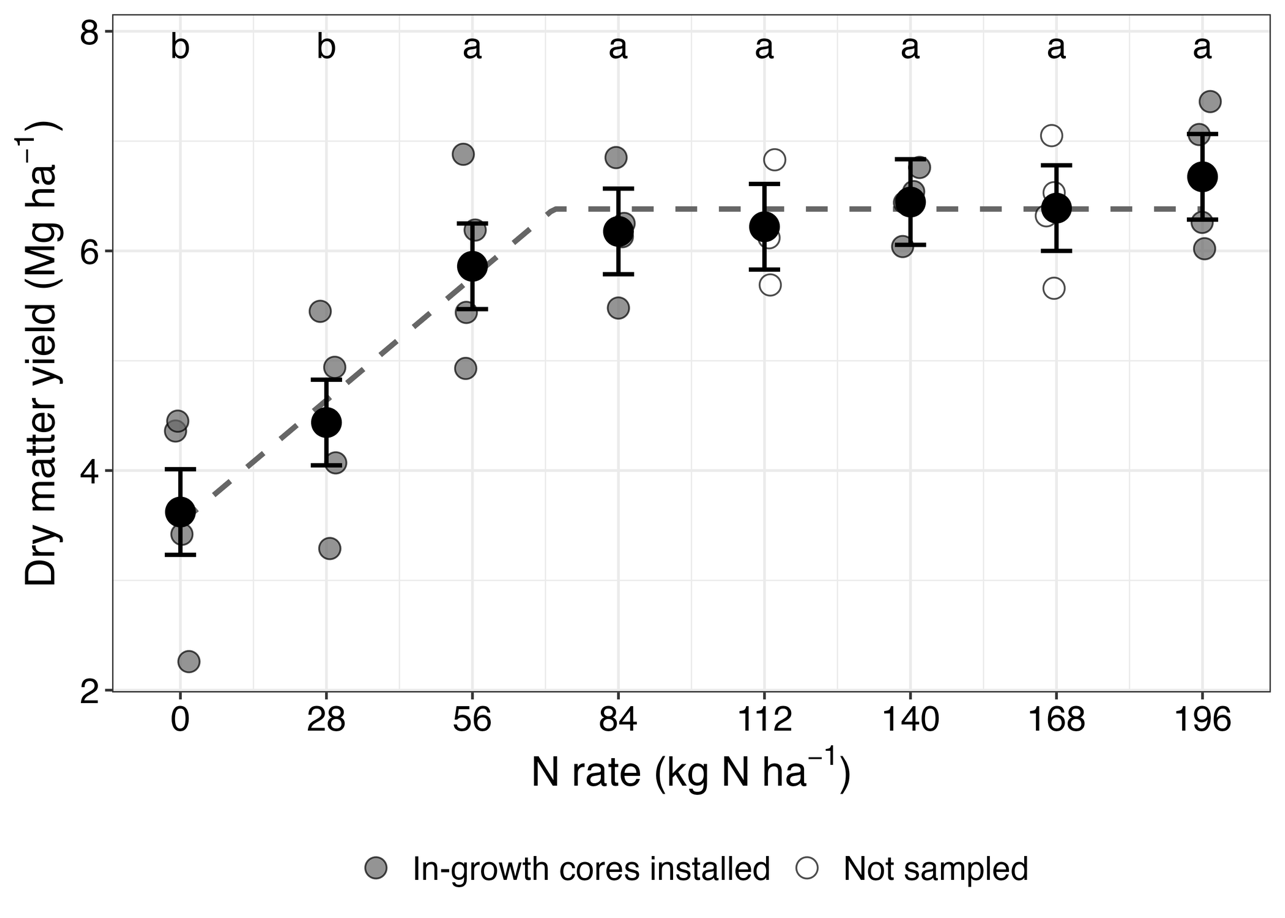

**Figure S2:** Switchgrass aboveground dry matter yield across the N fertilization gradient in 2024, the year in-growth cores were deployed. Small points are individual plots (n = 4 per N rate). Grey points are the six N rates sampled in this study; open points are the two field rates not sampled (112 and 168 kg N ha⁻¹). Black points and error bars are model-estimated means ± 95% confidence intervals for the sampled rates, from a linear model with N treatment and block. Letters mark significant differences among sampled N rates (Tukey HSD, p < 0.05). The dashed line is a linear-plateau model fitted across all eight N rates; yield reached a plateau at ~72 kg N ha⁻¹ (~6.4 Mg ha⁻¹). Yield data are from the KBS GLBRC data catalog.

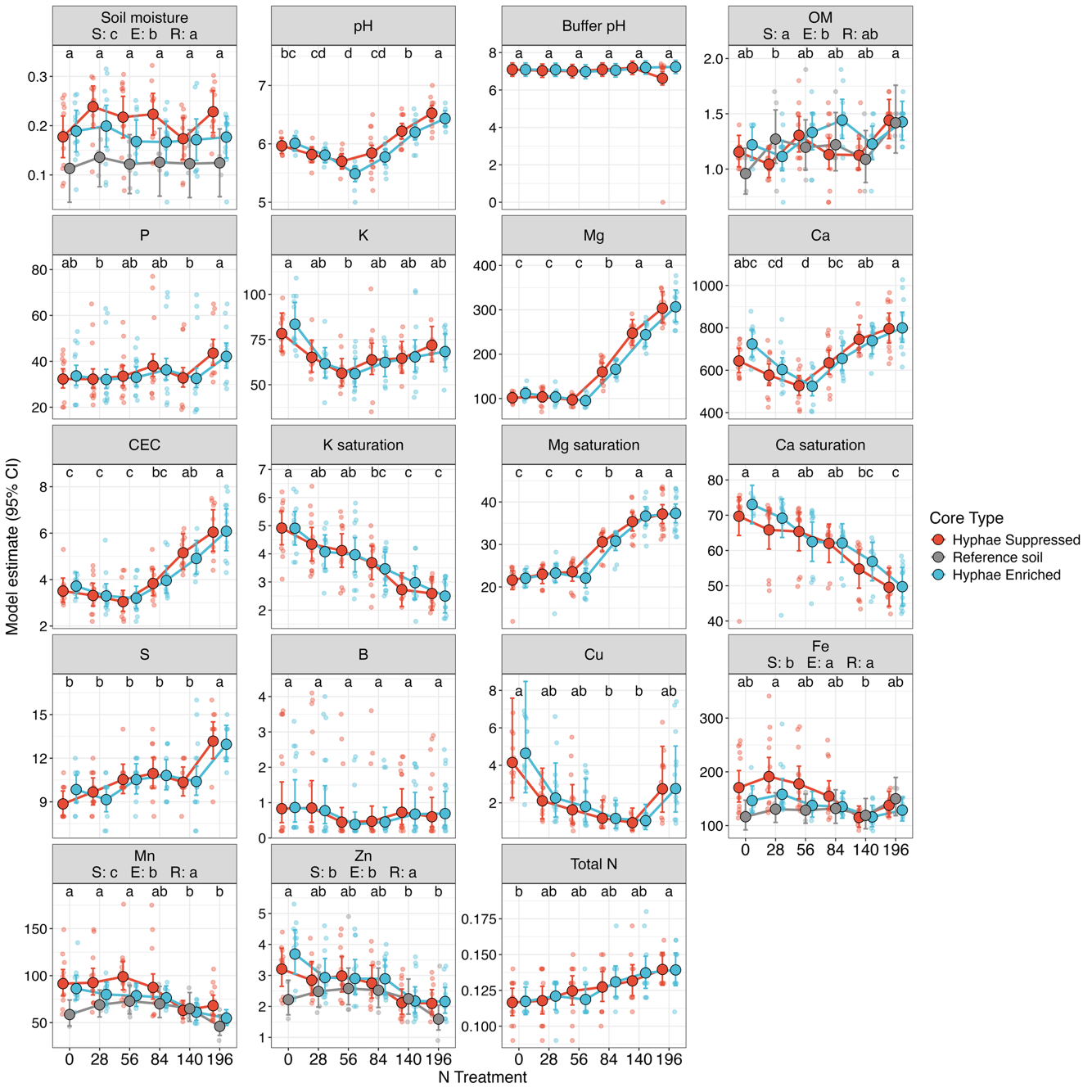
**Figure S3:**

**Figure S3:** Effects of N fertilization rate and core type on soil properties, macronutrients, and micronutrients. Small points are individual cores and large points and error bars are model-estimated means with 95% confidence intervals for hyphae-suppressed and hyphae-enriched cores. When core-type was significant, comparisons were made with the adjacent field reference soil (dark gray points). Letters for significant post-hoc core-type differences are shown in the associated panel title (S: Suppressed; E: Enriched; R: Reference). Estimates are from linear mixed models with core type, N treatment, their interaction and block as fixed effects, and random intercepts for plot and core pair. Some variables were log-transformed. Letters above each panel indicate differences among N treatments, averaged over core types (Tukey-adjusted, α = 0.05).

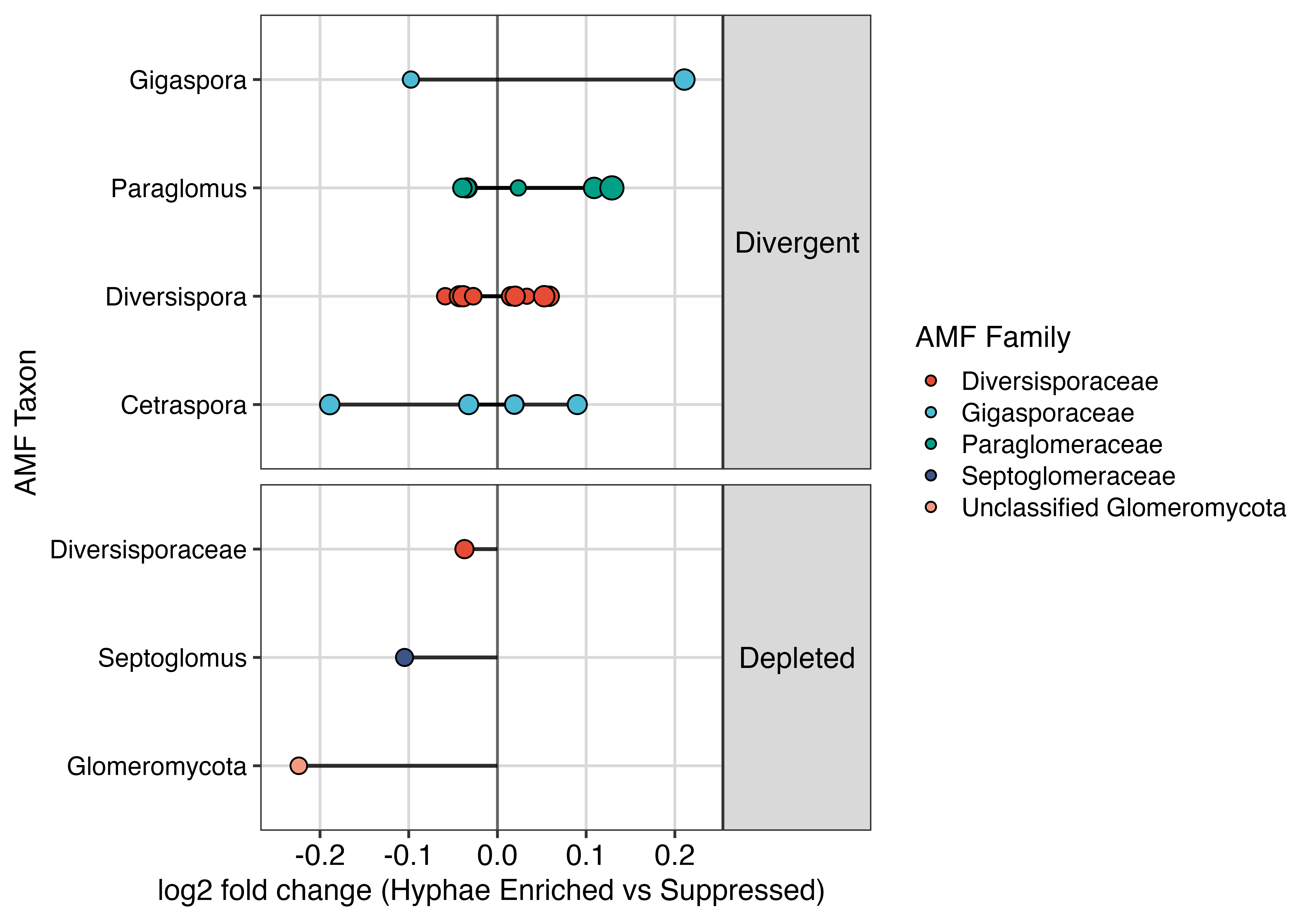
**Figure S4:**

**Figure S4:** AMF taxa differentially abundant between hyphae-enriched and hyphae-suppressed cores (DESeq2, adjusted p < 0.05). Counts were summed within each plot and core type, using only complete core pairs, and modelled as ~ plot + core type, so core types were compared within plots. Points are shrunken (apeglm) log₂ fold changes. Size is proportional to −log₁₀(adjusted p), and color indicates AMF family.

**Figure S5:**

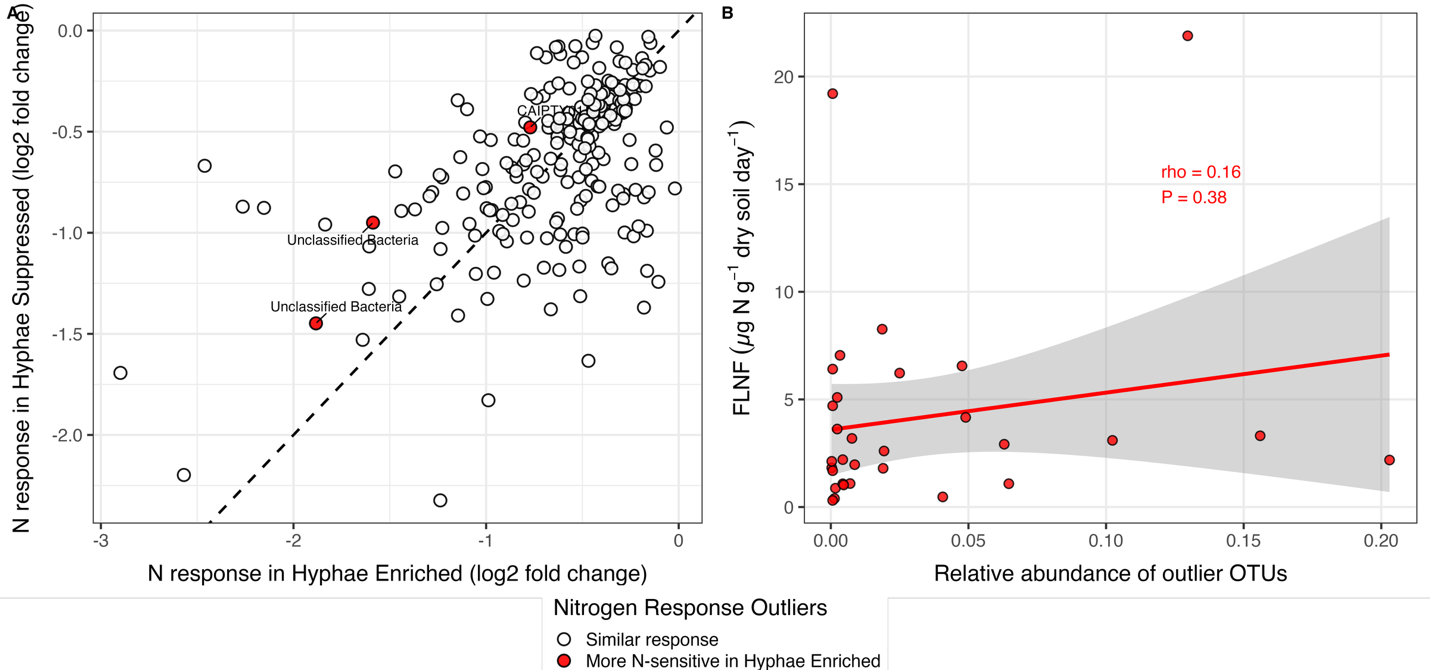
**Figure S5:** Diazotroph OTUs whose N response differed between core types, and their relationship with free-living N fixation (FLNF) **(A)** N responses of diazotroph OTUs that declined with N in both core types and were significant (adjusted p < 0.05) in at least one. Axes are DESeq2 N slopes (shrunken log₂ fold change per 20 kg N ha⁻¹) in hyphae-enriched (x) and hyphae-suppressed (y) cores. The dashed line is 1:1. Colored, labelled OTUs differed in slope between core types: a slope-difference term was tested within plots on summed counts from complete core pairs, with BH-adjusted p < 0.10 among the plotted OTUs. Red OTUs declined more steeply in hyphae-enriched cores. White OTUs had similar responses in both core types. **(B)** FLNF against the summed relative abundance (rarefied nifH reads) of each group of OTUs from (A), in cores where the group was detected. Lines are linear fits with 95% confidence bands, and labels give Spearman correlations (descriptive only, since cores are not independent). Statistical tests used linear mixed models of log(FLNF) with the abundance of each group, core type, N treatment, their interaction and block as fixed effects, and random intercepts for plot and core pair.

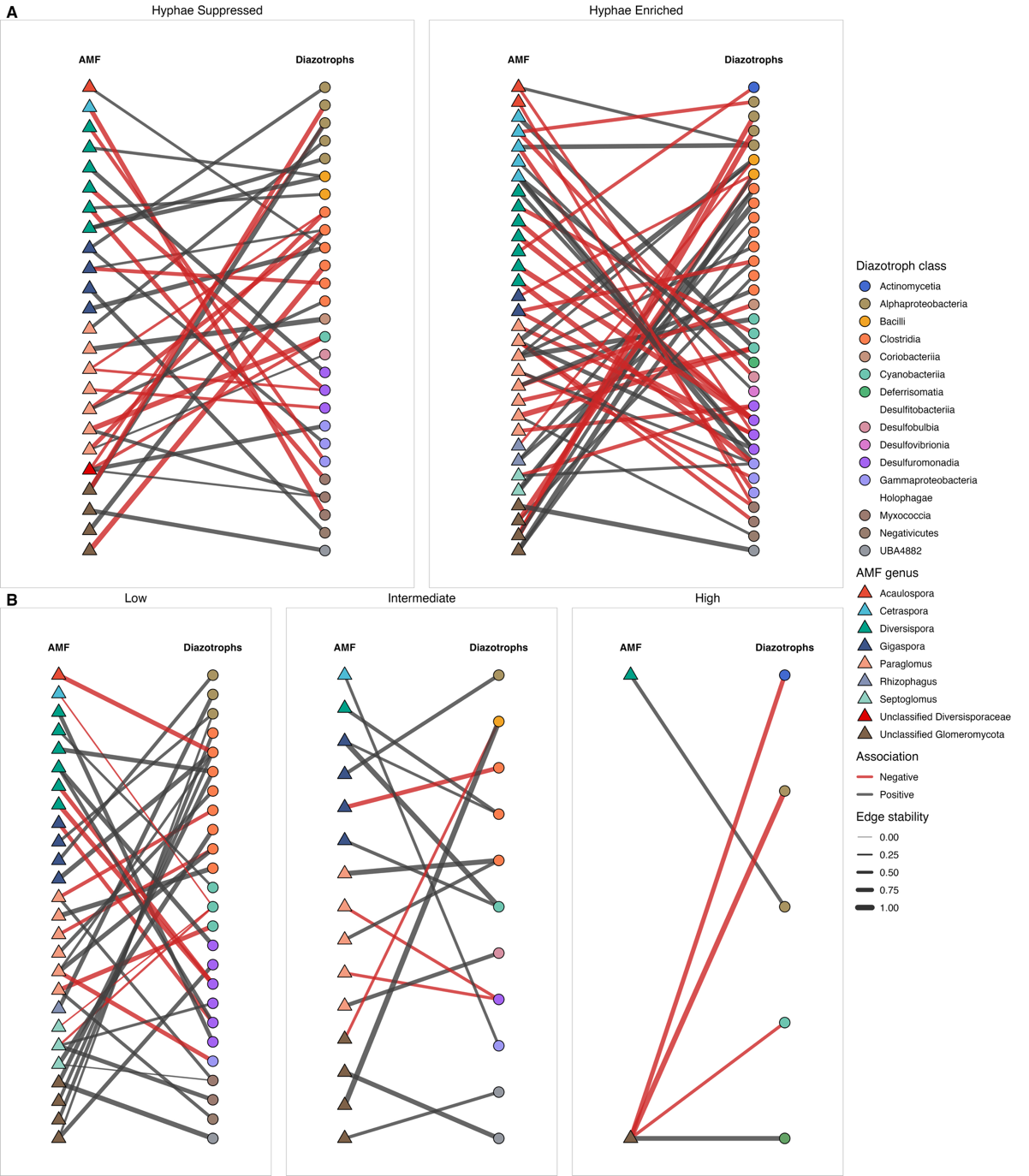
**Figure S6:**

**Figure S6:** Effects of core-type (A) or N fertilization (B) on AMF–diazotroph co-occurrence networks. **(A)** AMF–diazotroph associations in networks built separately for core type or **(B)** N-fertilization at low (0-28 kg N ha^-1^), intermediate (56-84 kg N ha^-1^), or high (140 – 196 kg N ha^-1^) levels of N. Only AMF–diazotroph edges are shown. Triangles are AMF ASVs, colored by genus, and circles diazotroph genera, colored by class. Edge width indicates stability (share of StARS subsamples selecting the edge). Grey edges are positive and red edges negative associations.

**Figure S7:**

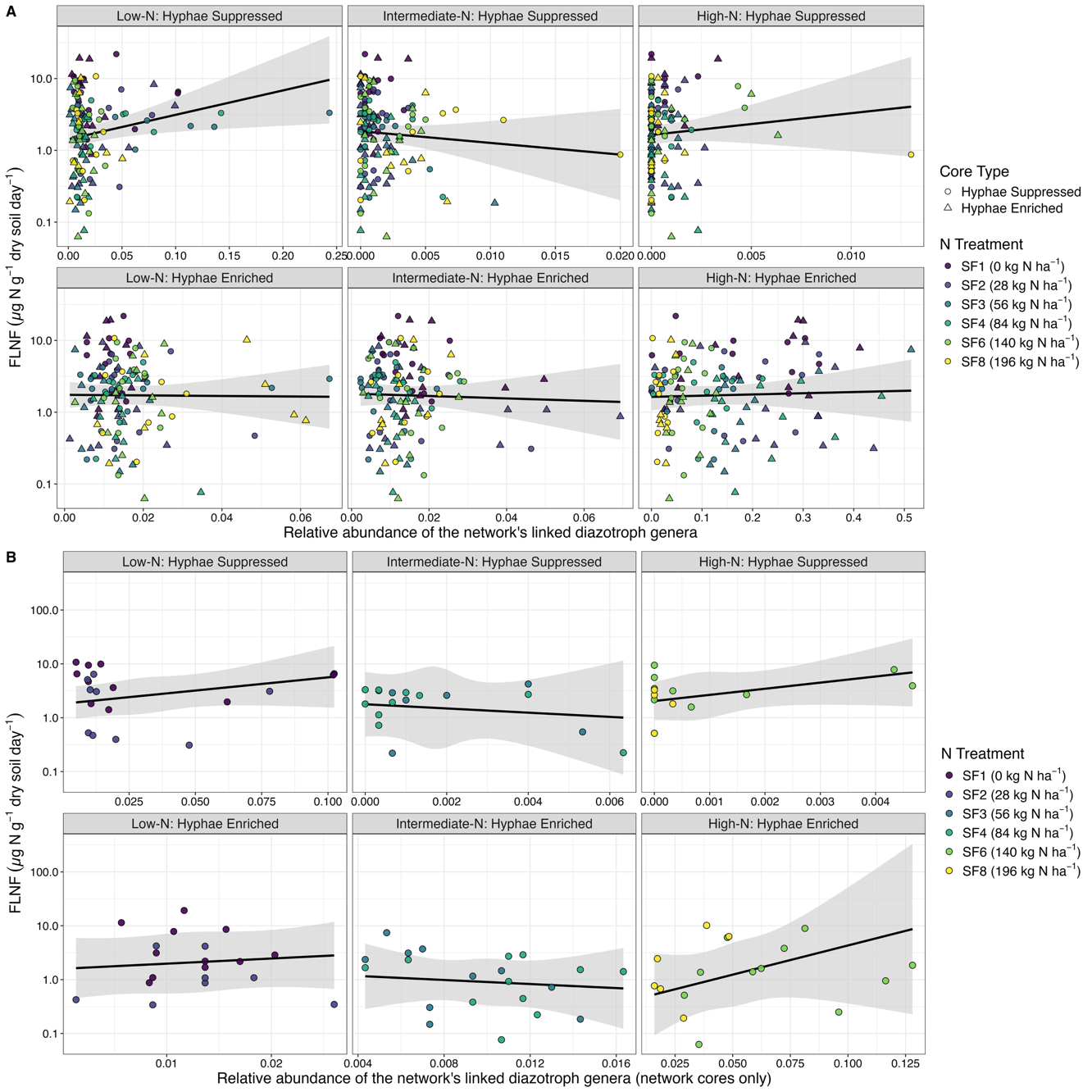
**Figure S7:** Relationship between free-living N fixation (FLNF) and the relative abundance of diazotroph genera in stable, positive AMF–diazotroph associations. Each panel shows one genus set: the diazotroph genera with at least one positive edge selected in ≥ 50% of StARS subsamples in that N group × core type network. Abundance is the summed relative abundance of all OTUs in those genera (rarefied nifH reads). **(A)** All cores. Points are cores, colored by N treatment, with shape indicating core type. Lines and bands are model-estimated trends with 95% confidence intervals, averaged over core type, N treatment, and block **(B)** Only the cores in each set’s own network (one core type and two N treatments). Points are colored by N treatment. Models included abundance, N treatment and block as fixed effects and a random intercept for plot. A second model that split abundance into within-plot and between-plot components gave the same conclusion. FLNF is shown on a log scale. Tests are reported in the text, with Benjamini–Hochberg correction across the six genus sets.
